# Rest, darkness, and disturbance by neighbors in group-living *Xenopus laevis* tadpoles

**DOI:** 10.64898/2026.12.23.776341

**Authors:** Isaac H. W. Yeow, Khaled Otba, Janie M. Ondracek

**Affiliations:** Chair of Zoology, TUM School of Life Sciences, Technical University of Munich, Freising, Germany; The Grass Fellowship Laboratory, Marine Biological Laboratory (MBL), Woods Hole, MA, USA

**Keywords:** Amphibian larva, Sleep, Rest–activity rhythm, Group composition, Pose estimation, Thigmotaxis

## Abstract

Rest in amphibian larvae has not been described, and whether it resembles sleep is unknown. We filmed eight groups of 3–10 *Xenopus laevis* tadpoles (stages 45–52) for up to 5 days on a 12 h:12 h light:dark cycle, combining tracking-free video analysis with pose estimation and proofread individual tracks (SLEAP, DeepLabCut). Tadpoles rested for much of the day and night and stayed close to the container wall. How they divided rest between light and dark depended on the group. Most groups swam more in the dark, but two groups rested more in the dark. In the two groups tracked by pose estimation through the night, rest fell after lights-off and recovered later in the night. In the group whose animals were identified individually, lower rest in the dark came from rest bouts ending more often rather than from animals settling less often. Swimming neighbors interrupted rest, and starts of swimming spread between nearby animals without a leader. These disturbances, however, explained little of the lower rest in the dark, and the animals did not make up for the rest they lost. Brief sound playbacks produced no response. Tadpole rest is thus shaped by light and by the group composition, and testing whether it is sleep-like will require constant darkness, rest deprivation, and stimuli that reliably elicit responses.

**Summary statement:** Neighbors interrupt rest: Xenopus tadpoles in groups wake each other up, do not compensate for the rest they lose, and differ between groups in whether they rest more at night.

## INTRODUCTION

Behavioral sleep is defined in animals by a set of behavioral criteria: a reversible and maintainable state of quiescence, often in a typical species-specific posture or place, with a raised arousal threshold, regulated by a circadian clock and by a homeostatic drive that produces rebound after deprivation (Campbell and Tobler, 1984; Tobler, 1988). Sleep or sleep-like states have now been described in non-vertebrate animals ranging from insects to cnidarians (Keene and Duboue, 2018; Lakhiani et al., 2023) as well as in vertebrates including reptiles (Shein-Idelson et al., 2016), birds (Low et al., 2008) and fish (Leung et al., 2019; Yokogawa et al., 2007).

Amphibians, in contrast, remain among the least studied vertebrates with respect to sleep (Libourel and Herrel, 2016). Does amphibian sleep resemble the sleep of its aquatic anamniote ancestors? Or rather, does it share features of sleep found in other terrestrial vertebrates? Although there are more than 9,000 species of amphibians, the status of amphibian sleep remains difficult to interpret.

In one of the few amphibian sleep studies, J. A. Hobson recorded from the brains of bullfrogs in 1967 and reported that changes in EEG amplitude could not be related to sleeping behavior; he concluded that bullfrogs do not sleep (Hobson, 1967). In contrast, a similar study conducted in 1968 by the same author concluded that several species of tree frogs showed signs of sleeping behavior that could be related to EEG activity (Hobson et al., 1968). More than 50 years later, there is still no consensus on the state of sleep in amphibians, much less how rest and activity are organized in amphibian larvae.

Tadpoles of the African clawed frog, *Xenopus laevis*, are an important model for vertebrate development and for the neural control of locomotion. In hatchling tadpoles (stage 37/38), which hang motionless from their cement gland, tonic inhibition from the hindbrain reduces activity and responsiveness to touch (Lambert et al., 2004), and dimming of light triggers swimming via the pineal eye (Jamieson and Roberts, 2000). In older larvae, photoreceptors deep in the brain continue to link ambient light to swimming (Currie et al., 2016).

At stages 45–52, free-swimming, filter-feeding tadpoles have lost the cement gland and move almost continuously. When given a choice between a light area and a dark area, free-swimming tadpoles preferred the light most strongly during the day, and this preference was modulated by serotonin (Bruno et al., 2022). Singly housed tadpoles (stage 46/47) moved more in the light than in the dark, a pattern found to be driven by the pineal complex rather than an endogenous circadian clock (Heshami et al., 2026).

In the wild, *X. laevis* tadpoles form coordinated schools (Katz et al., 1981), as do group-housed tadpoles (Fig. 1). Whether tadpoles show periods of quiet rest, and how rest is distributed between light and dark has not yet been described. In a group, the behavior of one animal can affect its neighbors, for example when a swimming animal displaces a resting one with its wake. Studying rest in groups therefore requires following many small animals for many hours, including under infrared light at night. Pose-estimation tools such as SLEAP (Pereira et al., 2022) and DeepLabCut (Lauer et al., 2022; Mathis et al., 2018) locate every animal reliably, but maintaining identities through whole nights of low-contrast infrared video requires extensive manual proofreading.

**Fig. 1.**
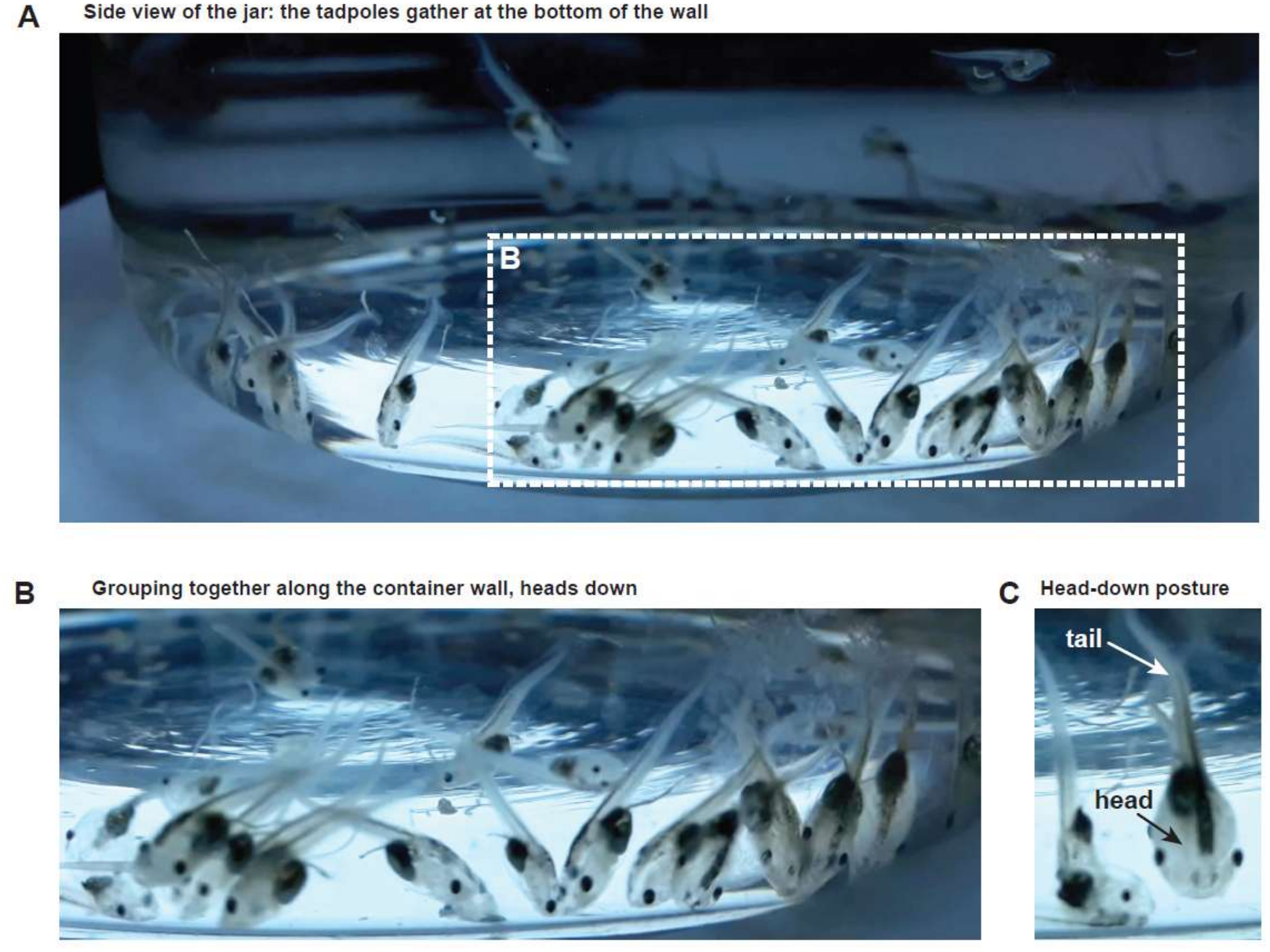
Group-housed *X. laevis* tadpoles school head-down at the container wall. Side view of a group of tadpoles filmed in daylight for illustration purposes (not one of the groups analyzed here). (A) Animals gather at the bottom of the container along the wall; dashed box, region shown in B. (B) Animals swim side by side in schools against the wall, head down. (C) Head-down posture: tail up, head and eyes at the bottom.

We therefore combined three approaches:

i) individual tracks with proofread SLEAP identities, which allow light and dark to be compared within each animal and show where in the container the animals rest and swim;
ii) a rest measure computed from pose-estimation positions identified with DeepLabCut where identities were not proofread;
iii) a tracking-free method that classifies the movement of every visible animal over 3-s windows, calibrated for each recording and validated against SLEAP, for all recordings.

Here we used these approaches to describe rest and activity in eight groups of 3, 5, 6 and 10 *X. laevis* tadpoles (stages 45–52) recorded over several days. We asked:

i) whether tadpoles rest more in the dark than in the light,
ii) whether rest changes over the course of the night and over successive days,
iii) whether activity patterns change depending on the composition of the group,
iv) where in the container tadpoles rest and swim, and whether this depends on light,
v) whether brief acoustic/vibratory stimuli reveal a difference in responsiveness between rest and activity, as expected for a sleep-like state.

## MATERIALS AND METHODS

### Animals

During recording sessions, small numbers of *X. laevis* tadpoles at Nieuwkoop and Faber stages 45–52 (Nieuwkoop and Faber, 1994) were housed together in 350 ml of rearing medium (10% Steinberg’s solution) in a plastic transparent container (diameter = 8 cm, height = 8 cm). For the duration of the recording (up to a maximum of 5 days) animals were fed tadpole brittle (Nasco) on days 1, 3, 5; and the rearing medium was replaced on days 2 and 4. The room temperature was 22.5 °C. Animal procedures were approved by the Institutional Animal Care and Use Committee of the Marine Biological Laboratory (Protocol 19-08D, Addendum 4, 28 June 2019).

### Recording Session: Group composition

Within-group sizes differed between groups (Table 1, Fig. S1). Group 3-A was the most uniform (size ratio = 1.08; defined as the ratio of the eye distances of the largest and the smallest animal) and group 6-A, which included two clearly larger animals, was the most varied (size ratio = 2.20; see Table S1 for individual measurements).

**Table 1.** Group composition and recordings. Size ratio: ratio of the eye distances of the largest and the smallest animal (median per size rank over frames in which all animals were found). Tracking-free refers to the detection of still and swimming animals in every frame without following individuals (see Methods); ’Hours analyzed’ refers to the tracking-free analysis.

| Group | N (animals) | Size ratio | Eye distance (mm) | Recording period (2019) | Hours analyzed | Analysis methods and notes |
|---|---|---|---|---|---|---|
| 10-A | 10 | 1.30 | 2.8–3.7 | 5–9 Jul | 75 | Tracking-free |
| 10-B | 10 | 1.36 | 2.3–3.2 | 14–17 Jul | 68 | Tracking-free |
| 10-C | 10 | 1.63 | 2.4–3.9 | 29 Jul–2 Aug | 92 | Tracking-free; SLEAP positions; auditory playbacks; |
| 6-A | 6 | 2.20 | 2.8–6.2 | 22–25 Jul | 54 | Tracking-free; SLEAP positions + identity, automatic validation; animal interactions |
| 5-A | 5 | 1.28 | 3.8–4.9 | 10–14 Jul | 97 | Tracking-free; DeepLabCut positions |
| 5-B | 5 | 1.51 | 3.1–4.7 | 17–21 Jul | 93 | Tracking-free; DeepLabCut positions |
| 5-C | 5 | 1.92 | 3.2–6.1 | 25–29 Jul | 72 | Tracking-free; DeepLabCut positions |
| 3-A | 3 | 1.08 | 4.8–5.2 | 2–7 Aug | 116 | Tracking-free; SLEAP positions + identity; auditory playbacks, blind manual scoring |

Eight groups are reported here recorded over the course of a month (Table 1).

### Recording Session: illumination and data acquisition

In the following text, a “session” refers to one continuous recording of a group, between setting up the container or a break for feeding and cleaning; most sessions contained one light and one dark phase.

Room lights went off at approximately 20:38 and on at 08:31, giving approximately 12 hours of darkness (11.9 h of darkness and 12.1 h of light when calculated from switch times measured in the videos). The container stood in a Faraday cage lined with black paper to limit disturbance from laboratory activity; it also blocked most of the overhead room light. During the daytime, the recording area was illuminated by a lamp emitting visible and UV light (Exo Terra Solar Glo) and by an infrared lamp (850 nm, 54 LEDs, 10 W; BAODE) placed beside the camera. During the night, the Solar Glo lamp was turned off, and the infrared lamp remained on so that the animals could be filmed in the dark; only the visible and UV light therefore changed between light and dark. Light intensity at the water surface was not measured.

The animals were filmed from above with a near-infrared-sensitive camera (acA1300-60gm, Basler AG) at 2 frames per second (fps), nearly continuously except for brief breaks for feeding and cleaning, using Pylon (Basler AG) or custom software (ZR View, Robert Zollner).

### Video recording and timing

Depending on the recording session, images were stored as Motion-JPEG AVI files using a Matrox frame grabber (ZR View software), as single images with the clock time and a frame counter burned in, or as image files at 10 fps of which every fifth was a new exposure; duplicate frames were removed before analysis. All movement measures use real time at the true rate of 2 fps.

### Clock time of every frame

Clock time was reconstructed from the time stamps burned into the images, from the file times of the Motion-JPEG files, or from the file counter of the camera (10.0001 files/s), and checked against the light switches seen in the videos. These agreed with the schedule to within 2 min in all but two sessions, whose start was then set from the light switches (Supplementary Methods). Time of night was therefore always measured from the switches seen in the videos.

Light and dark frames were separated by their median brightness inside the container (two-cluster split per session) or, where a camera adjustment prevented this, at the light switch times. Brief darkenings of the image that were not light switches, and the recovery of unreadable video files, are described in the Supplementary Methods. On 24 July (group 6-A), the camera aperture or infrared illumination was adjusted shortly after lights-off with the experimenter in the dark room; this time (20:48–21:50) was excluded from all analyses, which left the results of that session unchanged (rest 43% in the dark vs. 64% in the light; 44% vs. 64% without the exclusion; every animal still rested less and swam faster in the first hours of darkness).

### Acoustic/vibratory playbacks

During the recording session of group 10-C and group 3-A, the container contained a waterproof earphone (AGPTEK IPX8) with its cable entering over the rim; the other groups were recorded without the speaker.

A custom-written script (Matlab R2018a, Mathworks) presented 1-s white-noise stimuli through the underwater earphone at the maximum output of the playback computer (sound pressure and particle motion in the water were not measured), 20–21 playbacks per session at jittered intervals of about 30–36 min over about 11.3 h. Stimulus times were logged by the playback computer to the millisecond and converted to video time. For one session the log was lost; a search for a visible trace of the stimulus in the video (speaker or cable vibration, surface ripples, reflections) found none, so that session was not included in the playback analysis.

### SLEAP models and tracking

Groups 10-C, 6-A and 3-A were tracked with SLEAP 1.6.6, using a skeleton of four points (tectum, left eye, right eye and gut; Fig. S2) and a top-down approach (a centroid model and a centered-instance model, both U-Nets). The model was trained on 415 labeled frames with 2,210 labeled animals from groups 3-A and 6-A, including brightened dark frames, and refined in rounds of prediction and correction. On the validation frames, the centroid model found 97% of the animals with no false detections, and the body points were placed with a median error of 0.7 px (about 0.14 mm). Architecture, training settings and labeling are described in the Supplementary Methods.

For the infrared videos in the dark, frames were brightened with FFmpeg (https://ffmpeg.org) in order to achieve a clear visualization of the tadpole body parts. The same model was used to label and track the dark sessions of groups 6-A and 3-A. Identities were linked between frames by SLEAP’s flow-based tracker (oks, hungarian), limited to the number of animals (six tracks in group 6-A and three in group 3-A) and to a window of two frames.

For single nights, the tracking settings differed: group 10-C was tracked with a separate model trained on 32 of its own frames, dark videos were brightened with settings chosen per night, and in the night of 3–4 August of group 3-A a lower detection threshold was used and false detections on the earphone were removed, so that animals at or under the earphone are underrepresented in that night (Supplementary Methods).

### SLEAP Identity tracking of individual animals – Group 6-A and 3-A

Identities were proofread by hand (I.H.W.Y.) for two consecutive sessions of group 6-A (23 July from 11:55 and 24 July from 19:17) and one light session of group 3-A; for the other SLEAP-tracked recordings (group 10-C; the middle of the first night of group 6-A), only positions were used. At 2 fps the animals moved far between frames, and most identity swaps occurred when two animals crossed or overlapped. Identity swaps were found by examining SLEAP’s velocity-based suggestions and by playing the videos with 10-frame trails. Swaps were corrected by hand, typically about 300 frames per 24-min video (about 10%). SLEAP’s identity model could not tell the animals apart reliably from single frames and was not used. Corrected tracks were exported as HDF5 analysis files. Each animal’s position was the mean of its tectum, eye and gut points, sampled every 0.5 s.

The start of the first tracked session was set from the two light switches seen in its videos (see “Clock time of every frame” section). Not all videos were tracked; the periods covered by each tracked recording are listed in Table S2. The middle of the first night (about 7.2 h) was tracked with the same SLEAP model, but identities were not proofread; it was used only for identity-free measures (rest and the identity-free approach test). The light–dark comparisons of the second session use its first part (evening light and first hours of darkness), which matches the first session.

Identities were checked at every video boundary by body size and position continuity, and every suspected swap was checked by eye. One light session of group 3-A (2 August, 8.0 h, ending before lights-off) was tracked and proofread in the same way. The time during which the earphone was handled was excluded (Supplementary Methods).

### Positions from DeepLabCut (groups 5-A, 5-B and 5-C)

For one night of group 5-B and light-phase recordings of groups 5-A and 5-C (Table S2), the eyes, tectum and gut of all animals were annotated by K.O. with multi-animal DeepLabCut 3.0 (ResNet-50, PyTorch engine). The model used here (iteration 2, snapshot 110) had been trained on 624 hand-labeled frames from 34 videos and refined in several rounds of outlier correction (Supplementary Methods). Points were assembled into animals with the skeleton method, without DeepLabCut’s identity network, which could not tell the animals apart; animal labels were not proofread and changed between animals, so per-animal analyses were not possible.

We used the unfiltered detections (points with likelihood < 0.5 discarded; 4.6–5.0 of the 5 animals found per frame). DeepLabCut’s filtered tracks were not used: smoothing along tracks whose labels jump between animals creates positions where no animal is, which lowered rest by up to 12 percentage points.

### Identity-free rest (groups 5-A, 5-B, 5-C, 6-A and 10-C)

Because DeepLabCut labels and the unproofread SLEAP tracks changed between animals, rest was also measured without identities: an animal detected at time t counted as resting when some detection lay within 2.5 mm of it both 1 s before and 1 s after (2.5 mm / s, the rest threshold; see section “Speed and rest”). Label changes therefore cannot create movement; a resting animal is scored wrongly only if another animal stops where it had been.

The identity-free measure was applied to all point-tracked recordings (Table S2): the DeepLabCut positions of groups 5-A, 5-B and 5-C and the SLEAP positions of groups 6-A and 10-C, so that rest could be compared between groups with and without identities. In group 6-A, where per-animal rest was also available, the identity-free measure was 2–5 percentage points lower (share of time at rest, identity-free vs. per-animal measure; session 1: dark 43% vs. 45%, light 56% vs. 60%; session 2: dark 41% vs. 44%, light 59% vs. 64%). Rest over a whole light or dark phase was computed from the detections in each video; hourly rest and the two controls described in the Supplementary Methods used the tracks assembled over the whole session, after implausible jumps had been removed and short gaps bridged.

Our controls for missed animals and the measure of rest recovery through the night are described in the Supplementary Methods

### Tracking-free analysis of movement

Because individual identities could not be followed reliably through whole nights, we analyzed movement without tracking, using custom MATLAB code (R2024b, Image Processing and Statistics and Machine Learning Toolboxes; see Data availability). The tracking-free analysis was run on every recording session of all eight groups (Table 1). In group 3-A, only its positions were used (for the earphone and wall analyses), because with three large, translucent animals it often identified stationary false detections as still animals (still fraction 35% vs. 9% with SLEAP in the dark of 2 August).

#### Calibration

For each recording session of every group, J.M.O. marked every visible animal on 5 light and 5 dark frames chosen evenly across the recording. The analysis region was set by the outermost marked animal, and the detection threshold for each phase was chosen as the most sensitive threshold giving at most one false detection per frame, evaluated by leave-one-frame-out cross-validation. This fixed false-detection rate, rather than a best overall match, was used because false detections are stationary and would be classed as still, so an equal rate keeps sessions and phases comparable. If a frame contained more candidate spots than there were animals in the group, only the darkest *N* were kept (*N* = group size), because the tadpoles were usually the darkest objects in the image. A light or dark phase of a session was analyzed only if detection found at least 40% of the hand-marked animals; this excluded the dark phases of group 3-A on 3–4 and 4–5 August (7%).

#### Movement detection

Each frame was divided by its median brightness inside the container. Dark, animal-sized spots were enhanced by dividing by a Gaussian-smoothed local background (local contrast), and a static background (median contrast map of 120 frames per phase) was subtracted to remove fixed structures. Because image noise varied across the container, the resulting map was divided by the local noise level, measured at each position as the robust spread (median absolute deviation) of the contrast map over the sampled frames, and smoothed and limited to 0.5–4 times the container median value.

Large fixed dark objects, such as the earphone and its cable, and areas with fixed false detections were excluded from the analysis (Supplementary Methods).

#### Movement analysis

Every 30 s across each recording session, every detected animal was followed for 3 s in six 0.5-s steps by matching an image patch of its body between frames (normalized cross-correlation within a limited search radius, with checks for ambiguous matches and image edges, and correction for any shift of the container). Animals that could not be followed (mostly large fast swimmers) were counted as lost. Each followed animal was assigned to one of four classes: swimming, in place, still, or drifting (Table S3). Class assignments were checked visually on example strips for every class and phase.

#### Group movement analysis

Per light or dark period, we computed (for groups 10-A, 10-B, 10-C, 6-A, 5-A, 5-B and 5-C; class fractions per night, with the light phase of the following day; drifting animals per session and phase)

i) the fraction of followed animals in each movement class,
ii) the fraction of detected animals that were lost,
iii) and, for samples with at least three drifting animals,

a. their movement polarization (length of the mean unit vector of their displacements) compared with the value expected for random directions,
b. and their mean rotation about the container center (Fig. S3).

#### Tracking-free analysis: Validation against SLEAP

For group 6-A, all animals had been located with SLEAP (see section “SLEAP models and tracking”) in the 3 h around lights-off of one night (session 24 Jul 19:17). For this analysis, the identities were not used; the position of each SLEAP instance was the mean of its tectum, eye and gut points. For every analysis sample covered by SLEAP we compared

i) our detections with the SLEAP animals inside the analysis circle (matched within 15 px),
ii) our movement class of each matched animal with a class obtained from SLEAP alone, by linking SLEAP positions from one 0.5-s step to the next (nearest position within 30 px) and applying the same rules, and
iii) the class fractions obtained when every SLEAP animal was followed with our method, i.e. the fractions we would report if no animal were missed.

### Scale and image calibration

The pixel size in the plane of the container floor was measured from an image of a calibration grid and followed across the two changes of camera position from the container rim, giving 4.96–5.13 px per mm; each session was analyzed with its own scale (Supplementary Methods). Only values in millimeters depend on the scale; the tracking-free analysis worked in pixels.

### Speed and rest

Speed and rest were computed per animal from the proofread SLEAP identities (group 6-A, both sessions; group 3-A, 2 August, light only). Positions that jumped more than 30 mm between consecutive samples were removed (0.2%), and gaps of up to 2 s were bridged by linear interpolation when their ends were less than 30 mm apart. Speed was defined as the displacement over ±1 s divided by the elapsed time. The distribution of speeds was bimodal, with a slow mode near 1 mm/s and a swimming mode near 7 mm/s; an animal was classed as resting when its speed was below 2.5 mm/s, between the two modes, and rest bouts were runs of at least 3 s. To show that conclusions did not depend on this choice, light/dark comparisons were repeated with thresholds from 0.6 to 10 mm/s, and with rest counted only in bouts of at least 30 s or 1 min (Supplementary Results). Light and dark were assigned from the image brightness, as for the tracking-free analysis.

### Rest synchrony

For every pair of animals (identity-tracked groups 6-A, 23–24 July, and 3-A, 2 August, light only), the time that both animals rested was divided by the time expected if they rested independently. The null distribution came from shifting one animal’s rest timeline by 5–30 min (200 shifts), which removes moment-to-moment coupling but keeps slower trends shared by all animals. Group spacing was the mean pairwise distance and the nearest-neighbor distance per sample.

### Animal interactions

#### Interrupted rest – with proofread identities

To test whether neighbors interrupt rest (using proofread identities of groups 6-A and 3-A), we used close passes by swimming animals as natural stimuli. An animal that had rested for at least 3 s was counted as having been approached when

i) a moving neighbor came within 5 mm of it, having been farther away for the preceding 2 s,
ii) no other animal was within 5 mm of it.

The approached animal was scored as “woken” if it moved more than 3 mm from its resting position within the next 5 s. We used a displacement rather than a speed criterion so that brief position errors during the close pass were not counted. The baseline was the same test applied once per second to rest with no other animal within 10 mm from 2 s before to 5 s after.

The expected number of moves after passes was the sum, over passes, of the baseline probability of moving away in the same phase and after the same rest duration (3–10, 10–30, 30–120 and >120 s), measured in all periods of rest with no other animal within 10 mm; observed and expected numbers were compared with a one-sided Poisson test.

The share of approached animals woken beyond baseline was computed as

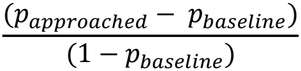

Light and dark were compared within animals with a two-sided sign test (the number of animals with a higher value in the dark, against a binomial distribution with p = 0.5). Robustness was tested with approach distances of 3 mm (with a 4-mm wake criterion) and 10 mm.

#### Starts and ends of rest bouts

To find out whether lower rest in the dark came from either animals settling less often or from rest ending more readily, each animal’s rest was split into rest bouts of at least 3 s. The start rate was the number of bout starts per hour awake (time not in rest bouts), and the end rate the number of bout ends per hour at rest; only changes between two tracked samples were counted. A bout end was attributed to an approach when it occurred within 5 s after a neighbor came within 5 mm. Because these 5-s windows covered only a small part of rest, approaches could account for few bout ends even though a bout was about three times as likely to end after an approach as when no other animal was within 10 mm. The effect of approaches on rest was estimated with a two-state model, in which the fraction of time at rest equals start rate / (start rate + end rate). For group 6-A this estimate matched measured rest within 0.7 percentage points. Rest was then recalculated with the approach-caused ends removed and the start rate unchanged. Dark and light rates were compared across animals with a two-sided sign test.

#### Interrupted rest – with identity-free positions

Where identities were not available (the DeepLabCut positions of group 5-B, the SLEAP positions of group 10-C and the unproofread middle of the first night of group 6-A), the same animal interaction question was asked without using identities. Without identities, the method followed places rather than animals. Each detection (one animal’s position in one frame) was linked to the nearest detection in the next frame if it lay within 2.5 mm; a chain of such links, allowing one missed frame, marked a place that stayed occupied. Such a place counted as a resting spot while it passed the identity-free rest test, and its rest duration was the time since it had become occupied and still. A detection counted as moving when no detection had been within 2.5 mm of its position 1 s earlier, that is, when an animal had just arrived there. An approach was a moving detection coming within 5 mm of a resting spot that had been still for at least 3 s and had had no other detection within 5 mm during the preceding 2 s.

The detected spot counted as “woken” if it was empty 5 s later (no detection within 3 mm in the last two frames), provided that at least as many animals were detected then as at the approach, so that a missed animal could not look like waking; an approaching animal that stopped on the spot counted as not woken, so label changes can hide wakes but not create them. The baseline and the comparison were as above (resting spots with no other detection within 10 mm from 2 s before to 5 s after, tested every second).

The identity-free test was calibrated on group 6-A with the identities ignored; it reproduced the effect of passes but not their light–dark difference, so it was not used to compare light and dark (Supplementary Methods). Whether passes followed rest through the night was tested with Spearman correlations over fully dark clock hours, between hourly rest and passes per animal-hour and per resting animal-hour.

#### Swimming behavior – swimming starts and coactivity, leaders versus followers

To test whether starts of swimming spread (using proofread identities of groups 6-A and 3-A), we asked for every end of a rest bout (≥ 3 s) of one animal whether each other animal that was resting at that moment started to swim within 3 s, compared with the same count after shifting the second animal’s timeline by 5–30 min, and separately for pairs less than 10 mm apart.

Coupling of activity was also measured in groups 6-A and 3-A. For each pair of animals, we compared how often one animal was moving (speed ≥ 2.5 mm/s) when the other was moving and when it was quiet, separately for pairs less than 10 mm and more than 30 mm apart. Chance levels came from shifting one animal’s timeline by 5–30 min, and the number of animals moving at once was compared in the same way.

Leadership was the asymmetry of this coupling over lags of 1–10 s (lead index: the increase in the second animal’s later movement after the first moved, minus the same in the reverse direction). Initiators of group activity were the animals whose movement ended a period in which all animals had been quiet for at least 10 s. Lead indices and each animal’s share of initiations were tested against 200 surrogates with shifted timelines (as described above), which keeps each animal’s overall activity and slow trends but breaks moment-to-moment coupling (so the expected initiator share reflects how often each animal moved). P was the share of surrogates with a lead index at least as far from zero (two-sided) or an initiator share at least as high (one-sided) as observed.

#### Recovery of rest lost to neighbors

To test whether animals made up for rest after being woken by a neighbor, we compared rest bouts that ended within 5 s of an approach with bouts that ended with no other animal within 10 mm. For each, we measured the time to the next rest bout and that bout’s length, matched for phase and for the length of the interrupted bout (3–10, 10–30, > 30 s). Differences were expressed per animal as geometric-mean ratios and tested across animals with sign tests.

Over longer periods, each animal’s session was divided into 10-min bins, and rest in each bin was related by linear regression to the number of times the animal had been woken by a neighbor in the preceding 30 min (558 bins). To separate a rebound from slow changes in rest, the regression included the animal’s own rest in the preceding 30 min and a separate baseline for each animal and phase. The P value came from 1000 repetitions with the wake counts shuffled among the bins of the same animal and phase.

### Body size within groups

Body size was measured in all eight groups: from SLEAP points in groups 10-C, 6-A and 3-A, from DeepLabCut points in groups 5-A, 5-B and 5-C, and by hand in groups 10-A and 10-B (Table 1). The distance between the two eyes was used, because both point-tracking projects placed these landmarks the same way, whereas the tectum and gut points were placed differently by the two labelers.

Without identities, the animals detected in a frame were ranked by eye distance and the median taken for each rank; in groups 10-A and 10-B, which were not pose-tracked, both eyes of every animal were marked by hand in four light frames (Supplementary Methods).

### Wall following and position

#### Wall definition

The inner wall of the container was located from the animals’ positions themselves, which formed a dense ring along it: in each 5° sector the wall was placed at the outer edge of this ring, and a circle was fitted through these points (Supplementary Methods).

#### Wall following and exploration – using proofread identities

In the identity-tracked groups (6-A and 3-A), an animal was near the wall when its body center was within 5 mm of it (about one body length). In a hypothetical situation, where animals were spread evenly over the container, they would spend 23% of their time within this band: this value served as the chance level. A center crossing was defined as an excursion more than 15 mm from the wall. Circling behavior was measured from the angular velocity around the container center over ±1 s; along-wall swimming was defined as the time near the wall with a tangential speed above the rest threshold, its direction (clockwise or counterclockwise as seen in the image) was recorded, and a direction reversal was counted when the direction changed after being held for at least 3 s. Laps per hour were the summed angular progress during along-wall swimming.

Preferred rest places at the wall and the direction of circling were described per animal, and whether rest and swimming followed the light along the wall was tested by correlating them with the brightness in 5° sectors, with P values from rotating the animals’ profile around the container (Supplementary Methods).

In group 10-C, the use of the space around the earphone was compared between the 45 min before its placement and the periods after it. In groups 3-A and 10-C, the share of animals 3–12 mm from the earphone was compared with the share expected from each animal’s own distance to the wall, obtained by turning its positions around the container center (Supplementary Methods).

### Time of night and days in the setup

For each sample of the tracking-free analysis (groups 10-A, 10-B, 10-C, 6-A, 5-A, 5-B and 5-C; group 3-A by blind manual scoring) we computed the hours since the lights-off seen in that recording (or the scheduled lights-off where a recording started in darkness) and pooled samples into 1-h bins per night. The night profiles show these bins as hours from lights-on, so that each night is followed by its light phase. The dark phase of a night and the light phase that followed were compared only where both covered at least 2 h (21 of 26 nights). For the comparison of the first and last 3 h of darkness and the following light phase, counts were pooled over all nights of a group, so that each night contributed the hours it covered. Days in the setup were counted from the start of each group’s first session (when the animals were placed in the container). For each group, light and dark periods recorded in different sessions were merged, and the still fraction of each period was related to days in the setup. Two dark periods in which the infrared lamp was off, so that the image could not be analyzed, were removed (10 July 20:38–22:37, group 5-A; 26 July 20:38–21:15, group 5-C).

### Blind manual scoring (group 3-A)

In the dark sessions illuminated by infrared light, the large translucent animals of group 3-A appeared as little more than two blurred eye spots, and tracking-free automatic detection was unreliable. Their behavior was therefore scored manually by J.M.O. with a custom tool. For every playback, two control times were drawn from the same session and phase (within ±30 min of the sound and at least 2 min from any sound). Each clip showed 10 s before to 5 s after the event (real frames, 4× speed, cropped to the container) with three switchable views (contrast-boosted, background-subtracted and frame-difference motion). Clips of a session were shown in random order without information on their type. Four sessions were scored (starting 3, 4, 5 and 6 August; 384 clips in all: 88 playbacks, 176 control times and 120 light clips degraded to dark-phase quality). For each animal, the scorer recorded its state before and after the event as quiet (no visible movement of body or tail), fidget (visible movement while the head stayed within a circle of 30 px, about half a body length, around its starting position) or swim (the head left that circle). Displacement by a neighbor’s wake without the animal’s own movement was not counted, and in case of doubt the lower state was chosen.

To test whether poorer visibility in the dark inflates “quiet”, 30 clips per session were taken from random light-phase times and degraded to dark-phase quality (the session’s dark/light illumination pattern, animal contrast reduced to 0.3 of its light value, 0.7-px Gaussian blur, noise matched to dark frames, reduced gray levels and JPEG compression). These clips were mixed at random with all others and scored by the same rules.

### Statistics

Proportions were compared with two-sided Fisher exact tests, which remain valid for small counts, and combined across sessions with Mantel–Haenszel tests, which compare within each session so that differences between sessions do not bias the result. Trends across the night were tested per night with Cochran–Armitage tests for a linear trend in the hourly proportions (nights with at least 3 h of darkness; 25 of 26), and trends across days with least-squares regression of the still fraction per light or dark period on days in the setup, with a separate intercept per group. Whether swimming was more common in the dark than in the following light in more nights than expected by chance was tested with a two-sided sign test across nights. Because the same animals contribute to many samples, the samples are not independent, and all P values are approximate; we therefore report per-night and per-session results and emphasize consistency across nights and groups. Mixed models with night or group as random effects were not fitted: each group was recorded for only two to four nights, and each group composition occurred only once, so group could not be separated from composition, age, or recording dates.

For the identity-tracked analyses, the animal was the unit of replication. Each measure was computed per animal and phase in each session; each animal’s dark–light difference was averaged over the two sessions, and light and dark were compared across the six animals with two-sided sign tests (with six animals the smallest possible P value is 0.031). Animal-sessions were not treated as independent. Per-session values are reported to show whether effects were consistent across days.

Playback responses were compared with control times by Fisher’s exact test; differences are given with 95% confidence intervals.

## Use of AI tools

Claude (Anthropic) was used to help write and debug the custom MATLAB and Python analysis code, to check statistical tests, and to check values in the text against the analysis output. All code was run and all results were checked by the authors, who take full responsibility for the content of this article.

## RESULTS

### Tracking-free detection and validation against SLEAP

When calibrated to at most one false detection per frame, the tracking-free analysis found 65– 100% of manually annotated animals in light frames. In the dark, it found 67–100% in the groups of five and six, but only 40–60% in the groups of ten. We did not analyze phases with less than 40% of detections. Compared with SLEAP (group 6-A, 3 h around lights-off), the tracking-free analysis detected 75% (dark) and 71% (light) of the animals and tended to miss still and moving animals about equally often. It assigned the same movement class as SLEAP in 83–84% of cases (Table S4). Because stationary false detections are counted as still, the still fraction was somewhat higher than for SLEAP detections in the light (14% vs. 9%) but not for in the dark (9% vs. 8%).

### Swimming is more common in the dark than in the light

Each followed animal was classed as swimming, moving in place, still, or drifting (Table S3). In all groups except 5-B, fewer than half of the followed animals were usually still at any moment, in light and dark (Table 2); group 5-B was still most of the time (53–75%) and swam very little (7–18%). In 16 of 21 nights with at least 2 h of each phase, swimming was more common in the dark than in the light phase that followed (sign test across nights, P = 0.027; Fig. 2A). This was true for every night of groups 10-A, 10-C, 6-A, 5-A and 5-C, one of three nights of group 10-B, and in none of the three nights of group 5-B. The still class showed no consistent difference (higher in the dark in 8 nights, equal in 2, lower in 11; Fig. 2B). This was partly due to the fact that stationary false detections were counted as still, which dampened light–dark differences. Fewer animals were followed in the dark for all groups (3.4–6.4 per sample).

**Table 2.** Still and swimming fractions per night (followed animals, tracking-free analysis). Each night is shown with the light phase of the following day. First night after placement in the container is indicated with a †. Light or dark phases that are shorter than 2 h are indicated with a ‘–’ and were not used for comparisons. Trend: Cochran–Armitage z for the still fraction across the dark phase (positive, rising towards morning); * P < 0.05 (approximate value; see Methods section “Statistics”). X: fewer than 3 dark hours, trend was not calculated.

| Group, night | Still, dark | Still, light | Swimming, dark | Swimming, light | Animals followed per dark sample | Trend in still, dark (z) |
|---|---|---|---|---|---|---|
| 10-A, 5 Jul* | 12% | 15% | 61% | 43% | 3.6 of 10 | −1.9 |
| 10-A, 6 Jul | 30% | 22% | 37% | 28% | 4.3 of 10 | +2.6* |
| 10-A, 7 Jul | 42% | 41% | 20% | 13% | 4.3 of 10 | +15.5* |
| 10-A, 8 Jul | 40% | – | 30% | – | 4.0 of 10 | +6.9* |
| 10-B, 14 Jul* | 61% | 30% | 25% | 44% | 6.0 of 10 | −0.6 |
| 10-B, 15 Jul | 26% | 26% | 56% | 50% | 3.4 of 10 | −3.5* |
| 10-B, 16 Jul | 23% | 18% | 54% | 59% | 4.2 of 10 | −1.7 |
| 10-C, 29 Jul † | 23% | 31% | 42% | 27% | 4.4 of 10 | +6.5* |
| 10-C, 30 Jul | 15% | 21% | 57% | 37% | 4.4 of 10 | −1.9 |
| 10-C, 31 Jul | 30% | 40% | 35% | 21% | 6.4 of 10 | +4.5* |
| 10-C, 1 Aug | 48% | 54% | 20% | 14% | 4.1 of 10 | −3.1* |
| 6-A, 22 Jul † | – | 9% | – | 45% | – | X |
| 6-A, 23 Jul | 16% | 14% | 54% | 45% | 4.7 of 6 | +1.4 |
| 6-A, 24 Jul | 7% | 8% | 60% | 44% | 4.2 of 6 | +3.0* |
| 5-A, 10 Jul † | 18% | 20% | 37% | 26% | 4.3 of 5 | +5.7* |
| 5-A, 11 Jul | 27% | 28% | 34% | 15% | 4.4 of 5 | +3.3* |
| 5-A, 12 Jul | 40% | 36% | 19% | 10% | 4.6 of 5 | −4.5* |
| 5-A, 13 Jul | 34% | 41% | 21% | 12% | 4.6 of 5 | +4.0* |
| 5-B, 17 Jul † | 55% | 33% | 16% | 18% | 4.1 of 5 | +1.3 |
| 5-B, 18 Jul | 53% | 53% | 12% | 13% | 3.5 of 5 | +5.9* |
| 5-B, 19 Jul | 72% | 75% | 7% | 10% | 3.4 of 5 | +11.0* |
| 5-B, 20 Jul | 74% | – | 13% | – | 4.6 of 5 | +0.0 |
| 5-C, 25 Jul † | 13% | 15% | 43% | 30% | 4.2 of 5 | −5.7* |
| 5-C, 26 Jul | 16% | – | 37% | – | 4.6 of 5 | +3.5* |
| 5-C, 27 Jul | 27% | 26% | 25% | 15% | 4.7 of 5 | +13.2* |
| 5-C, 28 Jul | 34% | – | 19% | – | 4.8 of 5 | +12.8* |

**Fig. 2.**
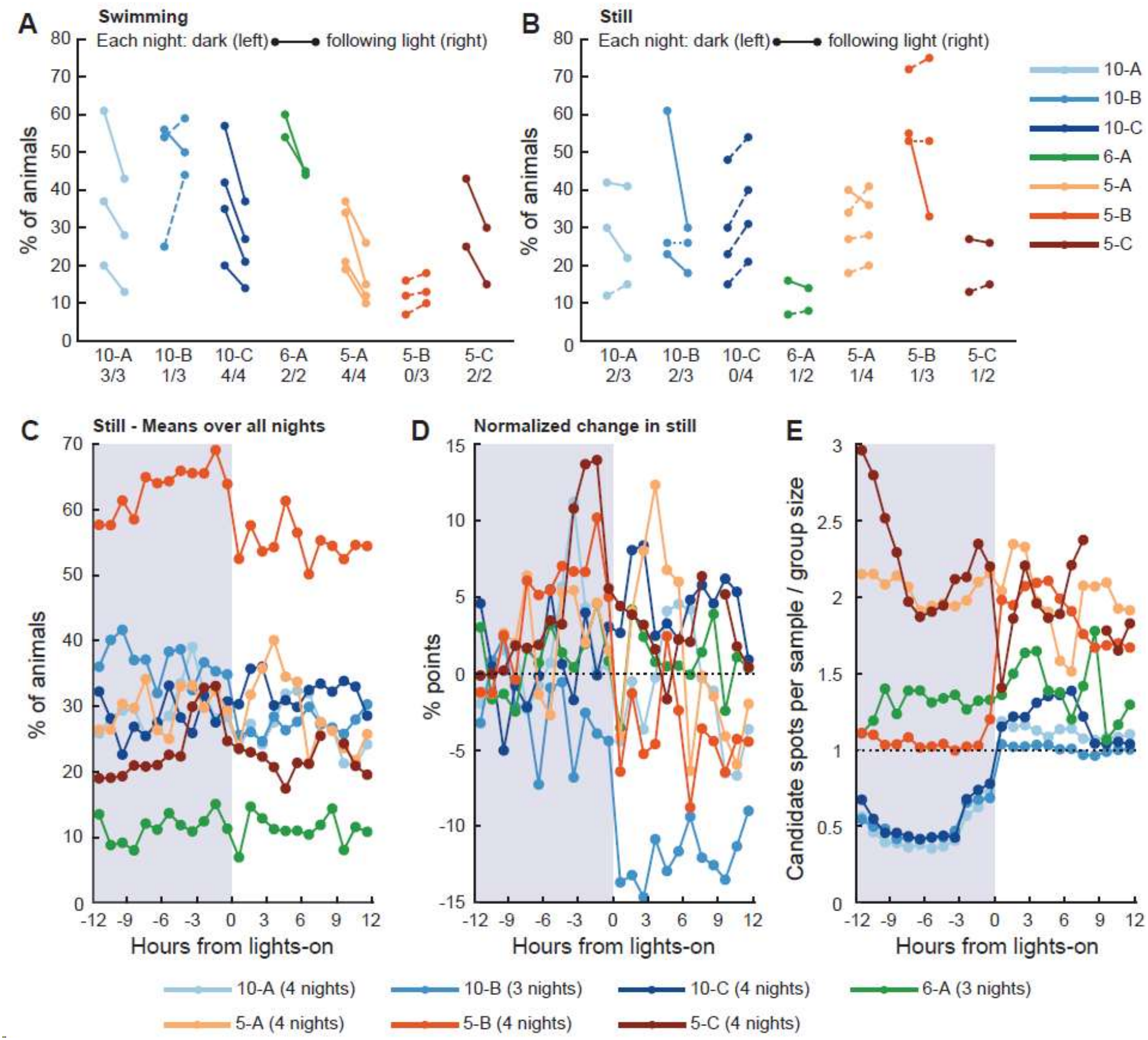
Swimming, stillness and detection in light and dark in seven groups (tracking-free analysis). Percentage of followed swimming animals (A) and still animals (B); the dark phase (left point) and the following light phase (right point) of each night with at least 2 h of both phases (21 nights total). Each line is one night; solid line: higher in the dark; dashed line: lower in the dark; dotted line: equal in light and dark. Numbers below the group names give the nights with a higher value in the dark / all nights for that group; values are listed in Table 2. (C) Still fraction per hour, from 12 h before to 12 h after lights-on. Each line is one group, the mean across nights (number of nights in the legend below; including the first night after placement), shown only for hours to which at least two nights contributed. (D) The same data plotted as the change from each group’s first 3 h of darkness. (E) Candidate spots detected per sample before only the darkest N were kept, divided by group size. Values above 1 (black dotted line) indicate false detections. Shading, dark phase.

### Stillness increases towards the end of the night in most groups

Across the night, stillness increased in most groups (Fig. 2C, D; Fig. S4A): pooled over nights, more animals were still in the last 3 h of darkness than in the first 3 h in five of seven groups. Within single nights, the still fraction rose significantly in 14 of 25 nights and fell in 4 (Table 2). In the groups of ten, fewer spots were detected in the middle of the night (Fig. 2E; Fig. S4B), whereas in groups 6-A and 5-B detection stayed stable through the night (Supplementary Results).

### Manual scoring shows the same late-night rise in group 3-A

Group 3-A, scored blind by hand because visibility was poor (Fig. S5), showed the same rise across the night, but only in its last scored night (4.4 days after placement): quiet rest rose from 11% in the first 3 h to 29% in the last 3 h before lights-on (trend P = 0.037; Fig. 3), whereas in its first scored night (1.4 days after placement) it stayed at 0–4% throughout. Light clips degraded to dark-phase quality were scored as quiet about as often as real light clips (7% vs. 6%; P = 0.55) and less often than dark clips (11%; P = 0.037; Table S5), so poorer visibility does not explain the higher quiet fraction in the dark.

**Fig. 3.**
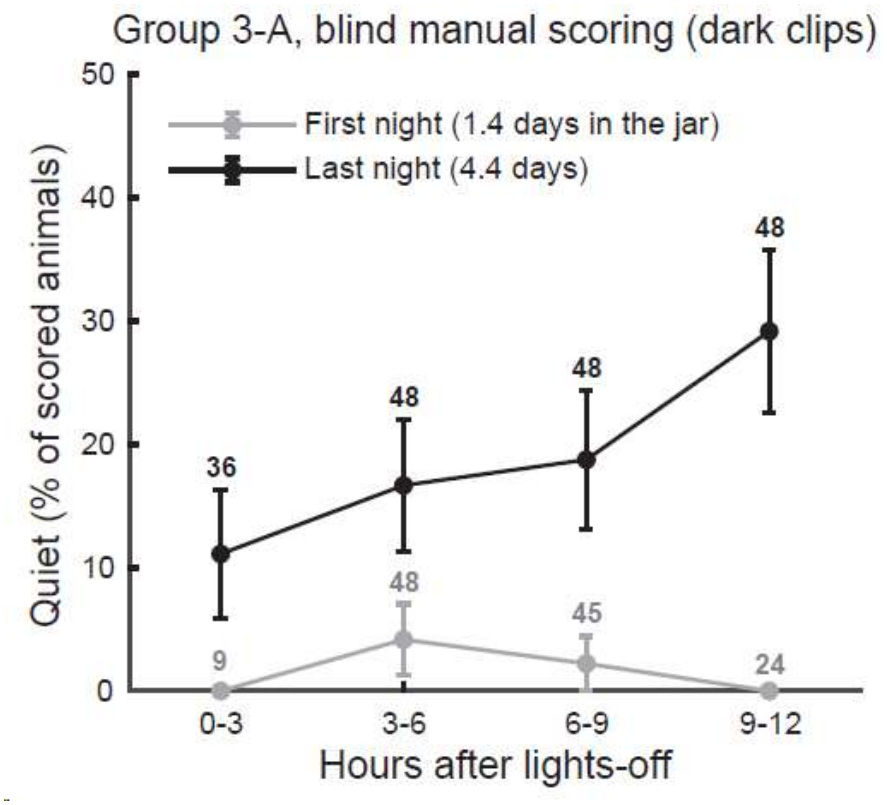
Quiet rest across the night in group 3-A. Share of scored animals that were quiet before the event, in 3-h windows after lights-off, in the first scored night (3–4 August) and the later night (6–7 August) (1.4 and 4.4 days in the container). Numbers give the scorings in each window (clips × three animals).

### Rest increased over the first days in the container

In the three groups recorded from placement in the container (10-A, 5-A and 5-C), stillness rose from day to day in both light and dark: in the light from 4–12% on the first day to 29–41% on day 3 or 4, and in the dark from 12–18% in the first night to 34–42% in the third or fourth, while swimming fell correspondingly. Adding fresh food on day 3 did not change rest in group 10-A. In group 3-A, quiet rest in the dark also increased over the days (2% at 1.4 days, 6% at 2.4 days and 19% at 4.4 days), and the late-night rise appeared only in the latest night (see above). Group 10-B, recorded from 2 h after placement, was the exception: its stillness fell over the days, although fewer than half of its animals were detected in the dark; in the other groups, changes across days were not consistent (Supplementary Results).

### Rest of individual animals in light and dark

#### Group 6-A: less rest in the first hours of darkness

With proofread SLEAP identities, every animal of group 6-A rested less in the first hours of darkness than in the light, in both sessions (12 of 12 animal-sessions; Table 3; Fig. 4A, B): rest took 45% and 44% of the time in the dark versus 60% and 64% in the light, and mean speed rose from 4.2–4.6 to 5.6–5.7 mm/s. This held for every rest threshold from 0.6 to 5 mm/s, because in the light most samples fell in a slow mode near 1 mm/s, whereas in the dark most fell in a swimming mode near 7 mm/s (Fig. 4C).

**Table 3.** Individual behavior in light and dark, group 6-A. Proofread SLEAP identities; values are means of the six animals in each session (24 July: evening light and first hours of darkness). Rest: speed below 2.5 mm/s calculated over 2 s. Last column: number of animals (out of six) with a higher value in the dark, averaged over both sessions, and sign-test P. †: driven by the 24 July session only. The 24 July session excludes 20:48–21:50, when the camera was adjusted with a person in the room. Including that hour changed all values by at most 1.5 units and no test result, except for ††, direction reversals (100 vs. 78 per hour; higher in the dark in 6 of 6 animals, P = 0.031).

| Measure | 23 Jul, dark | 23 Jul, light | 24 Jul, dark | 24 Jul, light | Animals with higher values in the dark (n, P) |
|---|---|---|---|---|---|
| Rest (% of time) | 44.5 | 59.9 | 43.5 | 63.5 | 0 of 6 (0.031) |
| Rest bouts per hour | 147 | 178 | 136 | 212 | 0 of 6 (0.031) |
| Median rest bout (s) | 6.1 | 6.8 | 6.4 | 6.0 | 2 of 6 (0.69) |
| Mean speed (mm/s) | 5.7 | 4.6 | 5.6 | 4.2 | 6 of 6 (0.031) |
| Near the wall (% of time) | 88.7 | 94.7 | 90.1 | 89.9 | 1 of 6 (0.22) |
| Center crossings per hour | 41 | 16 | 39 | 21 | 5 of 6 (0.22) |
| Direction reversals per hour | 116 | 101 | 98 | 79 | 5 of 6 (0.22)<br>†† 6 of 6 (0.031) |
| Laps per hour | 64 | 60 | 61 | 48 | 5 of 6 (0.22) |
| Clockwise circling (%) | 51 | 51 | 34 | 51 | 0 of 6 (0.031) † |

**Fig. 4.**
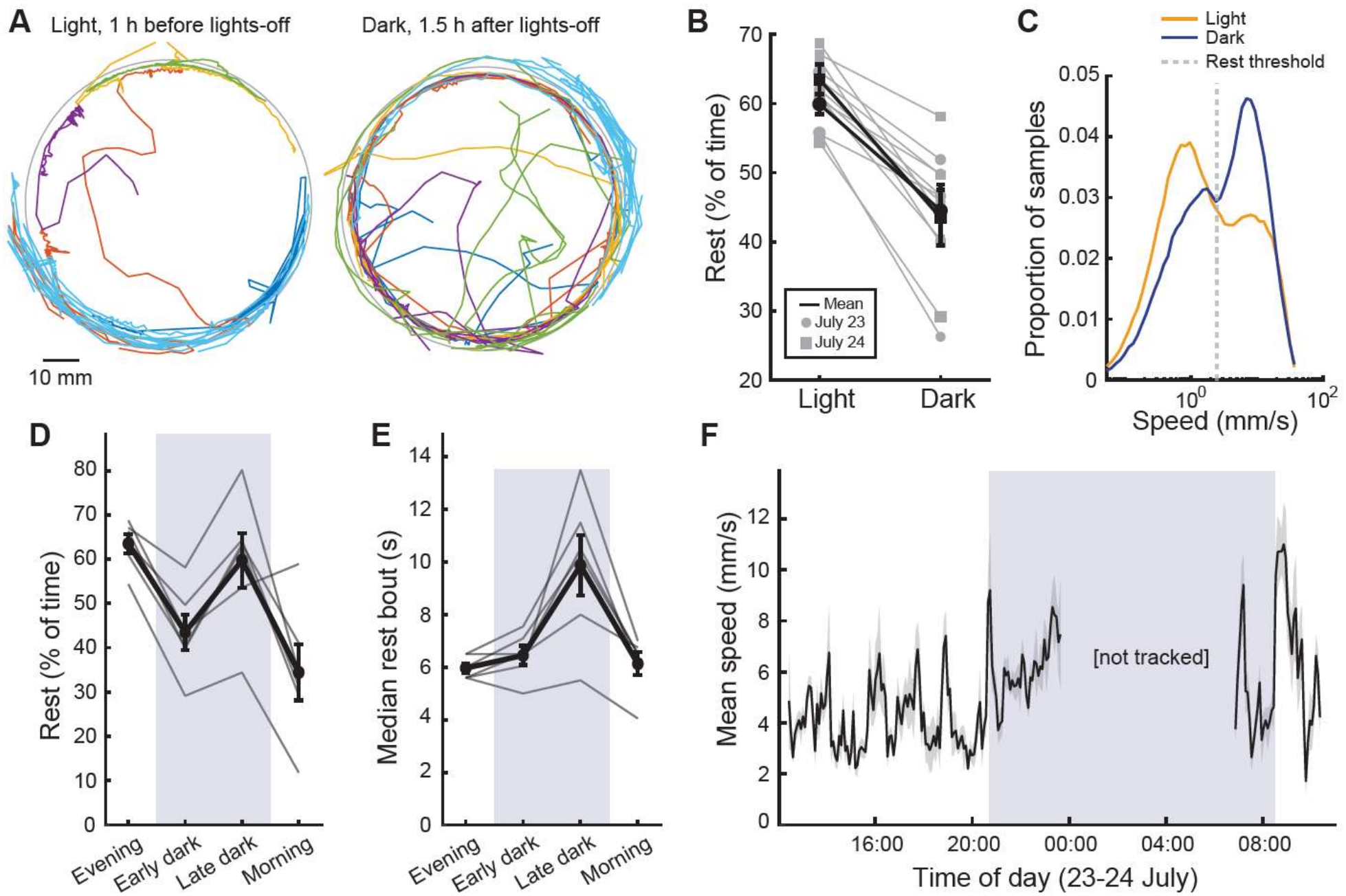
Individual movement in light and dark (group 6-A, proofread SLEAP identities). (A) Paths of the six animals over 2 min in the first session, 1 h before lights-off (light) and 1.5 h after it (dark), one color per animal; circle, container wall; scale bar, 10 mm. (B) Rest (% of time) per animal in the light and in the first hours of darkness; gray lines, single animals (circles, first session, 23–24 July; squares, second session, 24 July, evening and first hours of darkness, without 20:48–21:50); black, mean ± s.e.m. of animals. (C) Distribution of speed (0.5-s samples, all animals, first session) in the light and in the dark; dashed line, rest threshold (2.5 mm/s). (D, E) Second session by time of night: rest (D) and median rest bout (E) in the evening light, the first hours of darkness, the last 1.2 h of darkness and the morning after lights-on. Gray lines: single animals; black lines: mean ± s.e.m. of animals. Shading, darkness. (F) Mean speed of the group in 5-min bins over the first session. Gray shading around line, ± s.e.m. of animals; gray rectangle: darkness.

#### Group 6-A: rest recovered by the end of the night

By the end of the night (second session, last 1.2 h of darkness), rest had returned to the level of the evening light (60%, against 64% in the evening and 44% in the first hours of darkness; higher than in the first hours of darkness in all six animals), and rest bouts were longer (median 9.9 vs. 6.4 s; longer in all six animals, P = 0.031; Fig. 4D, E). Both light switches set off swimming: at lights-off in the first session, speed rose from 4.1 to 9.8 mm/s and rest fell from 59% to 22% (Fig. 4F), and lights-on was followed in both sessions by a burst of swimming in all six animals (P = 0.031) that declined over about 1 h.

#### Group 10-C: rest dropped at lights-off and recovered through the night

Group 10-C, whose SLEAP tracks (identities not proofread) cover a whole session, also rested less after lights-off, but its rest recovered through the night (Fig. 5): hourly rest fell from 79% in the last hours of light to 36–39% in the first 3 h of darkness, regained half of the fall about 6 h after lights-off, and returned to 70–76% after lights-on. Over the whole night, 12 of 13 animal tracks rested less in the dark than in the light (40% vs. 53%; P = 0.003), and the difference remained when only frames with at least 7, 8 or all 10 animals were counted, so it was not caused by animals missed in the dark.

**Fig. 5.**
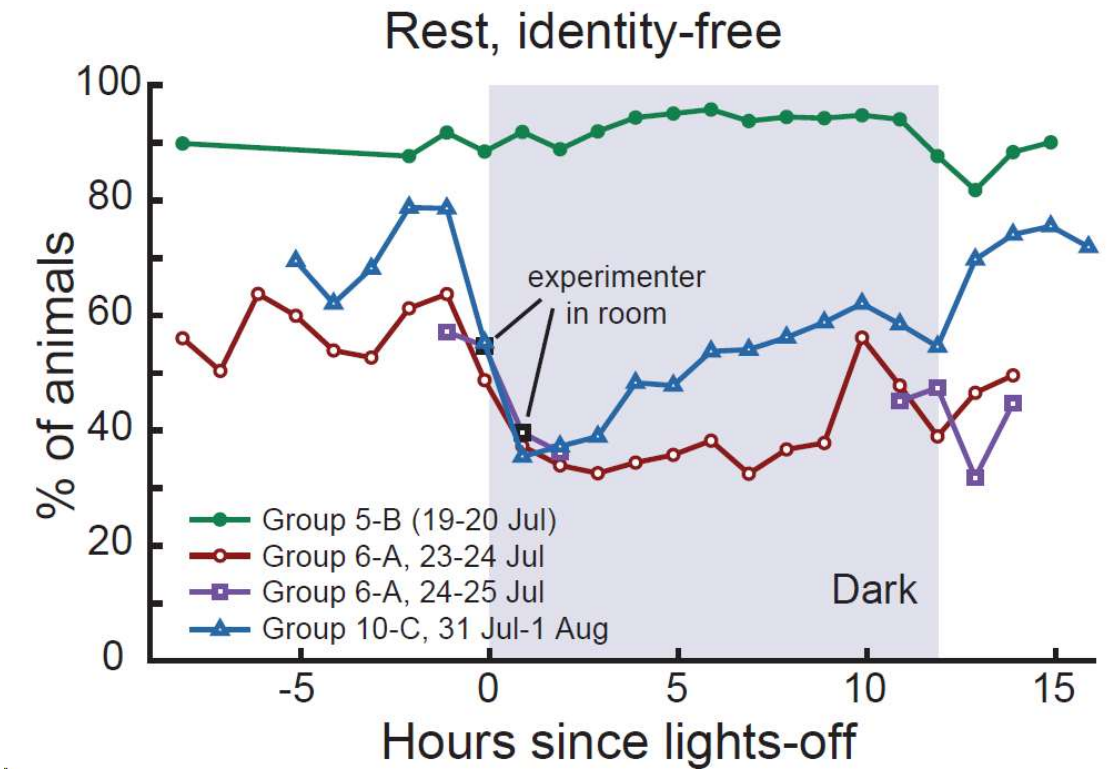
Rest through the night by hour. Group 5-B (DeepLabCut), group 6-A (SLEAP) and group 10-C (SLEAP); hours from lights-off; shading, darkness; lights-on marked. Each line is one group in one night (identity-free share of animal-samples resting per hour). Gaps (for Group 6A, 24-25 July) indicate hours not tracked. For this session, the experimenter was in the room from 20:48–21:50 on 24 July; these data (black squares) are shown for completeness but were excluded from all analyses.

#### Animals rested at the same time, but not close together

Animals tended to rest at the same time: in group 6-A, the time that the two animals rested together exceeded the expectation for independent animals by a median of 10% in the dark and 6% in the light (all 15 pairs above their null distribution), and in group 3-A by 3% (light). Resting animals did not gather together in either group (Supplementary Results).

#### Group 5-B rested most of the time

In group 5-B, DeepLabCut positions covered one night with nearly complete detection. With the identity-free measure, the animals rested 94% of the dark period and 88% of the light (Table S6). Rest was 88–92% in the evening light and 89–96% in every hour of the night, fell to 82% in the hour after lights-on and was back at 88–90% an hour later (Fig. 5).

With the same measure, group 6-A rested much less, and in the opposite direction: 41–43% in the dark and 56–59% in the light, in both sessions; over the whole first night, rest regained half of its fall only about 10 h after lights-off, against about 6 h in group 10-C (Fig. 5). The tracking-free analysis of the whole 5-B recording also showed more stillness in the dark than in the preceding light on the first three of four days (Supplementary Results).

Groups 5-B and 6-A also differed in composition (Table S1), which may contribute to their difference in rest: the five animals of group 5-B were of moderately similar size (eye distance 3.1–4.7 mm; largest/smallest 1.5), whereas group 6-A included two clearly larger animals (5.3 and 6.2 mm, against 2.8–4.4 mm for the others; ratio 2.2).

### Neighbors interrupt rest in light and dark

We observed that active moving animals often disturbed quiet resting animals. We quantified this in the identity-proofed group 6-A by counting how many times swimming neighbors passed within 5 mm of a resting animal. Over the two tracked sessions, these passes occurred 1,823 times: 702 times in about 6 h of darkness and 1,121 times in about 12.5 h of light, or 41 and 26 passes per animal-hour of rest.

After a pass, the resting animal moved away (more than 3 mm within 5 s) in 73% of cases in the dark and 64% in the light, compared with 44% and 42% for resting animals with no other animal within 10 mm. Allowing for how long the animal had already rested, this was 1.64 times (dark) and 1.52 times (light) the expected number (both P < 10⁻²⁴; Fig. 6A–C). The effect was found in every animal, was stronger for closer passes (Fig. 6B), and remained when passes that crossed the resting animal’s spot were left out.

**Fig. 6.**
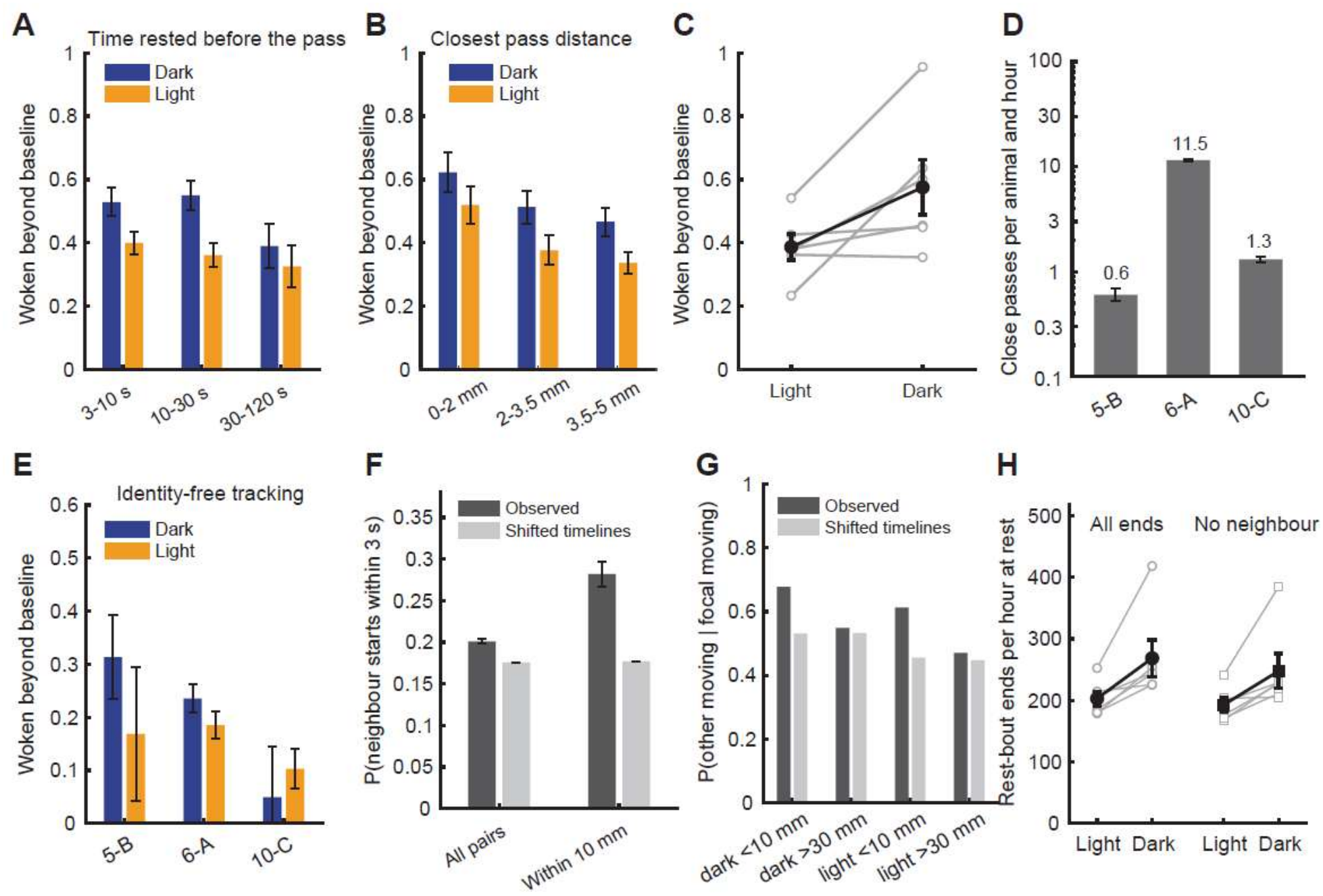
Neighbors interrupt rest. (A) Share of approached animals woken beyond baseline organized by how long the animal had rested before the pass, in the dark (blue) and light (orange). (B) The same data organized by the closest distance of the pass. (C) Light vs. dark per animal. Gray lines: single animals; black line: mean ± s.e.m. of animals. (D) Close passes (within 5 mm) per animal and hour (log axis; error bars, Poisson s.e. of the number of passes). (E) share of resting animals woken beyond baseline in the dark and light. (F) Probability that a resting neighbor started to swim within 3 s after an animal started to swim, for observed times (dark gray) and after shifting the neighbor’s timeline by 5–30 min, for all pairs and for pairs within 10 mm (shifted timelines, light gray). (G) Probability that another animal was moving while the focal animal moved, for pairs closer than 10 mm and farther than 30 mm, in the dark and in the light, and for observed and with shifted timelines. (H) Rest-bout ends per hour at rest in the light and the dark per animal, for all ends (circles) and without ends within 5 s of an approach (squares). Gray lines: single animals; black line: mean ± s.e.m. (all six animals higher in the dark in both cases, sign test P = 0.031). Error bars in A, B and E are s.e. from the binomial share of approached animals that moved away; in F, error bars are the binomial s.e. of the observed share. A–C, F–H: group 6-A, proofread SLEAP identities, both sessions (second session without 20:48–21:50). D, E: Identity-free test in group 5-B (DeepLabCut, 19–20 July; 53 close passes in 17.6 h, 5 animals), group 6-A (SLEAP, both sessions and the middle of the first night; 1,924 passes in 27.9 h, 6 animals) and group 10-C (SLEAP, 31 July–1 August; 270 passes in 20.6 h, 10 animals).

Passes also tended to wake resting animals more often in the dark than in the light (share of animals woken beyond baseline 0.58 vs. 0.39, mean of animals; higher in the dark in five of six animals, P = 0.22, sign test; Fig. 6C), and animals that had rested longer were not consistently harder to wake (Fig. 6A). The same effect was found in group 3-A, although close approaches were rare there because the three animals usually stayed far apart: after the 71 approaches by a neighbor, the resting animal moved away in 52% of cases, compared with 27% at baseline (P = 0.0002). Further details are given in the Supplementary Results.

### Identity-free analysis reproduces neighbor-driven interruptions in other groups

In groups 5-B and 10-C, where identities were not proofread, we asked the same question without identities, counting a pass as waking when the resting spot was empty 5 s later (calibrated in group 6-A with the identities ignored). Close passes were much rarer in these groups than in group 6-A (0.6 and 1.3 vs. 11.5 per animal and hour; Fig. 6D), but when they occurred, they also woke resting animals (Fig. 6E). This was true for group 5-B at night as well as in the light, and also for group 10-C in the light (P = 0.006). For the few passes in its short dark rest bouts, there was no detectable effect (Supplementary Results).

### Swimming activity spreads between animals

Starts of swimming also spread between animals: in group 6-A, when one animal ended a rest bout, a resting neighbor started to swim within 3 s in 20% of cases, compared with 17% expected by chance (shifted timelines; Fig. 6F), and in 28% when the two were within 10 mm. Starts spread in the same way in group 3-A (Supplementary Results).

Activity was also coupled from moment to moment, but only between nearby animals (Fig. 6G). When one animal was moving, a neighbor less than 10 mm away was also moving in 68% (in the dark) and 61% (in the light) of samples, compared with 53% and 45% expected by chance (shifted timelines), whereas animals more than 30 mm apart were hardly coupled (Supplementary Results).

### No “leaders” initiate activity

No animal led the group: in group 6-A, the other animals’ activity did not follow any one animal more than the reverse (all P ≥ 0.54), and leadership was unrelated to body size (Spearman ρ = 0.09); in group 3-A, too, no animal led activity (Supplementary Results).

### Lower amount of rest in dark is not due to neighbor interruptions

In the dark, the animals of group 6-A settled about as often as in the light (181 vs. 199 bout starts per hour awake; P = 0.22), but their rest bouts ended more often (269 vs. 203 ends per hour of rest; higher in the dark in all six animals, P = 0.031). Only few of these ends followed an approach by a neighbor (8% in the dark, 5% in the light), and without them rest still ended more often in the dark (248 vs. 193 per hour of rest; all six animals, P = 0.031; Fig. 6H). Neighbors therefore explained only a small part of the lower rest in the dark (estimated dark–light difference in rest −8.7 vs. −8.1 percentage points without approach-caused ends). Nor did they explain the drop of rest after lights-off and its recovery: the rate at which resting animals were passed did not change with rest through the night (group 6-A: ρ = 0.09, P = 0.79; group 10-C: ρ = 0.34, P = 0.31).

### Interrupted rest is not “recovered”

Animals did not make up for rest lost to neighbors: animals woken by a neighbor settled again just as quickly (median 7–13 s) and rested just as long as animals whose rest ended on its own (all P ≥ 0.22), and animals woken more often in the preceding 30 min did not rest more in the following 10 min (P = 0.91).

### Wall following behavior was prominent in the light and the dark

In group 6-A, tadpoles spent about 90% of their time within 5 mm of the container wall (wall following, or thigmotaxis), compared with 23% expected for an even spread (Table 3; Fig. 7A, B), and resting animals were at the wall 97% of the time in both light and dark. Wall following continued in the dark (89% vs. 95% and 90% vs. 90% of the time in the two sessions). The three large animals of group 3-A, tracked in the light only, stayed at the wall even more closely (98–99%). In all eight groups, positions from the tracking-free analysis lay within 5 mm of the wall in 54–90% of observations in the light (Fig. 7C; Table S7), a lower bound because animals at the glass were sometimes missed.

**Fig. 7.**
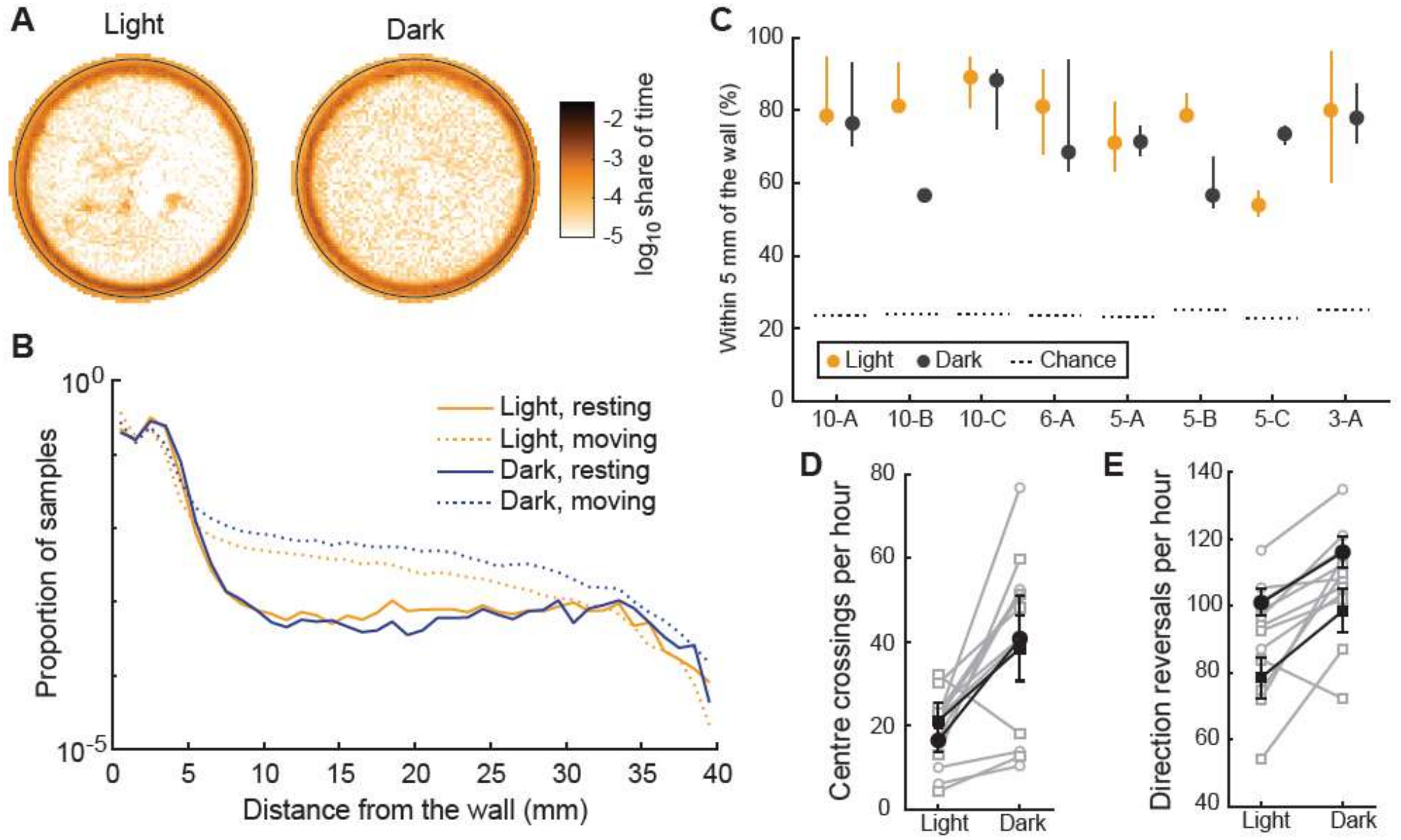
Wall following in group 6-A. (A) Where the animals were in the light (left) and in the dark (right): share of time per position (log scale), mean of the two sessions; circle, container wall. (B) Distance of the body center from the wall in the light (orange) and in the dark (blue), for resting (solid) and moving animals (dotted); all samples, log axis. (C) Share of animal-samples within 5 mm of the wall in all eight groups in the light (orange) and dark (black), from positions without identities (group-median container radius); dots, all sessions of a group combined; lines, range across sessions; dotted lines, share expected for even use of the container (22–25%). Values in Table S7. (D) Center crossings per hour and (E) direction reversals per hour in the light and in the dark; gray lines, single animals; black, mean ± s.e.m. of the animals of each session (circles, first session, 23 July; squares, second session, 24 July). Group 6-A, proofread SLEAP identities; first session, and evening and first hours of darkness of the second session without 20:48–21:50; A, B, D, E.

### Animals left the wall more often in the dark

In group 6-A, animals left the wall more often in the dark. Center crossings roughly doubled (41 vs. 16 and 39 vs. 21 per hour; higher in the dark in 11 of 12 animal-sessions), and moving animals spent more time away from the wall (Fig. 7B, D).

The animals also reversed their circling direction more often in the dark (116 vs. 101 and 98 vs. 79 reversals per hour; Fig. 7E). After the lights turned on, they circled the wall more than twice as fast (150 vs. 65 laps per hour) and reversed more often (168 vs. 107 per hour; all six animals, P = 0.031). They showed no preferred circling direction, and animals circling at the same time went the same way barely more often than expected (Supplementary Results).

### Rest places did not depend on the light

Rest places shifted about as much within a light or dark phase as across a light switch, and neither resting nor swimming followed the visible light along the wall (Fig. S6). Group 10-C, too, left the wall more often in the dark (90% vs. 97% of the time within 5 mm of the wall; 13 of 13 animal tracks; Supplementary Results).

### Animals avoided a novel object in open water

For the playbacks, a waterproof earphone was placed in the container. In group 10-C, it was lowered into open water after several days of recording without it, and the animals avoided the area around it: in the SLEAP tracks, they spent 1.5% of their time within 10 mm of it in the 45 min before placement, but only 0.4% from 30 to 73 min after placement, although this zone covered 17% of the container, and they still avoided it the next morning. Rest, speed, time near the wall and center crossings did not change (Supplementary Results).

The avoidance was stronger in the light. Relative to the share expected from each animal’s own distance to the wall, animals were near the earphone 0.15 times as often as expected in the light but 0.61 times in the dark in group 3-A (Table S8), and 0.40 and 0.75 times in group 10-C (Table S9), whereas the same place had not been avoided before the earphone was there (Supplementary Results).

### No measurable response to playbacks

Neither the automatic analyses of group 10-C nor the blind manual scoring of group 3-A showed a behavioral response to the 1-s white-noise playbacks.

In the SLEAP tracks of group 10-C, covering all 21 playbacks of the session, resting animals did not leave their spot more often after a sound than at control times (dark: 1 of 11 animals vs. 5 of 68; light: 0 of 12 vs. 2 of 54), and the tracking-free analysis of the same playbacks agreed (all P ≥ 0.07; Supplementary Results).

In group 3-A, the proportion of quiet animals that started to move was not higher after sounds than at control times, in the dark (8%, 1/12, vs. 28%, 8/29; P = 0.24) or the light (40%, 4/10, vs. 50%, 7/14; P = 0.7), and neither escalation from fidgeting to swimming nor freezing differed (all P ≥ 0.47). Because the stimulus produced no measurable response even in the light, these data cannot show whether responsiveness is reduced during rest.

## DISCUSSION

Free-swimming *X. laevis* tadpoles at stages 45–52 spent much of their time at rest, but how rest was distributed between light and dark depended on the group. In group 5-B, rest was more common in the dark and nearly continuous through the night (94% vs. 88% in the light), and the manually scored group 3-A also rested more in the dark.

In group 6-A, which contained two much larger animals, every animal rested less and swam faster in the first hours of darkness on both days; by the end of the night, rest had returned to light-phase levels and came in longer bouts. Swimming neighbors interrupted rest in this group, but they explained little of the lost rest, the animals did not make it up, and close passes were much rarer in the other groups. Rest increased towards the end of the night in most nights and over the first days in a new container. Throughout the experiments, the animals stayed close to the container wall and left it more often in the dark. Brief acoustic/vibratory stimuli elicited no measurable response, and responsiveness to passing neighbors was not reduced in the dark.

### More rest late in the night

Rest increased across the dark phase in most groups and nights, but not in every night, not in group 10-B, and not consistently in the first night after placement. In group 6-A, rest also came in longer bouts in the last hours before lights-on than at any other time of day.

Two explanations fit this pattern. A homeostatic sleep-like drive that builds up during activity would make rest more likely as the night progresses; alternatively, a circadian process could lower activity in the second half of the night in anticipation of lights-on, as described for the timing of sleep in larval zebrafish (Prober et al., 2006; Zhdanova et al., 2001). In *Xenopus* tadpoles, the preference for light over dark already oscillates over the day–night cycle (Bruno et al., 2022), so circadian modulation of light-guided behavior is still present at these stages. The present data cannot separate between these alternatives, because all recordings were made in a light/dark cycle and without sleep deprivation.

### Differences between light and dark

In group 6-A, every animal rested less after lights-off, and speed kept rising for about 3 h, so this was not merely a startle response to darkening, which triggers swimming in hatchling *Xenopus* tadpoles via the pineal eye (Jamieson and Roberts, 2000) and increases activity in larval zebrafish (Burgess and Granato, 2007). By the end of the second night, rest in group 6-A had returned to the level of the evening light and came in longer bouts compared to any other time. Both light switches thus activated the animals of group 6-A: lights-off for several hours, and lights-on, in both sessions, for about 1 h.

In contrast, group 5-B rested more in the dark, both with the identity-free measure (94% vs. 88%) and with the tracking-free analysis. The manually scored group 3-A did the same, mainly in its latest night. In group 3-A, degrading light clips to dark-phase quality did not reproduce this difference, so it was not an artifact of visibility.

The most obvious difference between these two groups is their composition: group 6-A contained two animals much larger than the others (eye distance up to 2.2 times that of the smallest). Alternatively, rest may become more nocturnal as tadpoles develop, as suggested by the larger group 3-A. With one group of each composition, which also differed in age and recording dates, these explanations cannot yet be separated. The fact that group 10-C, whose animals were smaller and more similar in size (largest/smallest eye distance 1.63), also rested less in the dark, although less strongly and with recovery through the night, argues against size differences as the only cause.

Interactions between the animals contributed to - but did not explain - the less consolidated dark rest of group 6-A. Passes woke resting animals in light and dark, and starts of swimming spread to nearby animals without a leader, so these interactions look like local disturbances rather than coordinated group movement.

One explanation is that an approaching neighbor that can be seen is tolerated, whereas in the dark, the water movement of an unseen neighbor detected by the lateral line acts as an unexpected stimulus. However, close passes caused only 5–8% of rest-bout ends, and without them, the dark–light difference remained almost unchanged (−8.1 instead of −8.7 percentage points). Even without neighbor-caused ends, rest broke more often in the dark in all six animals, while animals settled at about the same rate in light and dark. Nor did the rate at which neighbors passed resting animals change with the fall and recovery of rest through the night. The lower rest of this group in the first hours of darkness therefore reflects a general increase in activity or arousal in the dark which is compounded by the neighbors’ disturbances. Whether this increase is itself a consequence of the group’s composition, for example of water movement from the larger, faster animals at distances beyond those tested, or of age, cannot be decided from one group.

Approaches by the larger animals were at most slightly more disturbing per encounter (not at all when approaches up to 10 mm were counted) and were a minority of all approaches. The animals also did not seem to compensate for the rest broken by neighbors, neither within seconds nor over the following 10 min. Each disturbance cost only seconds of rest, so this is a weak test of homeostatic regulation, which in other animals is shown after hours of deprivation. It does show, however, that rest in these tadpoles is not tightly regulated on short time scales. Rest was also fragmented: most of it came in bouts shorter than 30 s, and bouts of a minute or more, the usual criterion for sleep in larval zebrafish (Prober et al., 2006), were rare (Supplementary Results).

Passing neighbors provided a first, natural test of responsiveness: animals were not less responsive in the dark, and responsiveness did not decline consistently over the first 2 min of rest, so dark rest in group 6-A showed no sign of the raised arousal threshold expected of sleep. Close passes were about 19 times rarer in group 5-B, which rested most of the night, than in group 6-A, which is most likely a consequence of their different rest, rather than a cause.

### Days in the setup

Rest increased over the days in the setup in most groups, most clearly in the three groups recorded from placement, and adding fresh food did not change rest, so the increase was not caused by food running out. Acclimation to the new container is the simplest explanation, but development over these days is confounded with it; light/dark comparisons should therefore be made within the same day, and the first day after placement treated as acclimation.

### No response to the playbacks

The 1-s white-noise stimuli did not change behavior in the light, when most animals were active, or in the dark. The lack of response even in the light means that the stimulus was probably too weak or not salient for the animals, rather than that responsiveness was reduced during rest. At these stages the inner ear is developing, there is no functional middle ear, and the lateral line is present; whether *Xenopus* tadpoles hear has not been tested directly (Simmons, 2019). A test of arousal thresholds will require stimuli that reliably elicit responses in active animals, such as graded mechanical or vibrational stimuli, delivered to resting and active animals.

### Wall following and group behavior

Tadpoles spent about 90% of their time within 5 mm of the container wall, in the light as well as in near-darkness, so this wall following (thigmotaxis) does not depend on vision. Touch or the lateral line are therefore the likely cues. Positions from the tracking-free analysis showed the same wall following in all eight groups (Table S7).

In *X. laevis* tadpoles and froglets, wall following (thigmotaxis) persists under infrared light and is barrier-driven: at a convex wall, the animals swim straight on rather than turn to follow it (Hänzi and Straka, 2018), so in a round container it can arise without any attraction to the wall itself. In larval zebrafish, in contrast, wall following is used as a measure of anxiety (Schnörr et al., 2012). The constant wall following of our tadpoles in light and dark makes such an interpretation unlikely here. Darkness did not reduce wall following, but the animals left the wall about twice as often and reversed their circling direction more often, consistent with more exploratory swimming at night.

Similar interactions shape rest in other animals that live in groups. In *Drosophila*, flies kept in same-sex groups slept less in total than isolated flies, and sleep decreased further as more flies were added. The group’s sleep/wake activity was also synchronized across the group (Liu et al., 2015).

Group living can thus both disturb rest (Liu et al., 2015) and increase the need for it later (Ganguly-Fitzgerald et al., 2006). In our tadpoles, passes by neighbors interrupted rest, but we found no sign that the lost rest was made up.

In larval zebrafish, the best-studied aquatic larvae, one-week-old animals avoid each other with discrete swims, and this avoidance is driven by the lateral line. Lateral-line input was found to be necessary for the avoidance behavior, and water vibrations alone could elicit it (Groneberg et al., 2020). In zebrafish, visual responses to neighbors change with age, from dispersal at one week old to aggregation at three weeks old (Harpaz et al., 2021).

The local, leaderless coupling of activity in our tadpoles, and the tendency of passing neighbors to be more disturbing in the dark, fit a mechanosensory disturbance similar to that described in larval zebrafish that vision may dampen in the light. If the response of *Xenopus* tadpoles to neighbors also changes with stage, this could contribute to the differences between our groups. Sleep of larval fish is usually measured in animals housed singly, so how neighbors shape rest in aquatic larvae has received little attention, although group life is known to shape sleep in mammals, from dominance effects in group-housed mice (Karamihalev et al., 2019) to shorter sleep in larger groups of wild baboons ((Loftus et al., 2022); reviewed by (Chakravarty et al., 2024)). In natural ponds, where many tadpoles school in water too murky for vision to reach far, interactions mediated by the lateral line may be the rule rather than the exception (Foster and McDiarmid, 1982).

The tadpoles avoided a novel object placed in open water. In contrast, rest, speed, and wall following were unchanged. The tadpoles therefore detected the object and adjusted where they swam without a general change in arousal, consistent with avoidance of unfamiliar objects, which in fish and amphibian larvae is shaped by the predation risk they have experienced (Brown et al., 2013). Because the object was the playback earphone, this also shows that its presence, rather than the sound, changed the animals’ use of space, which needs to be considered when stimulus devices are placed in the arena.

Zebrafish larvae also avoid novel objects, an avoidance that changes during development and is reduced by environmental enrichment (Gatto et al., 2024; Gjinaj et al., 2025). That the tadpoles avoided the earphone mainly in the light suggests that the avoidance was visually guided. For the playback experiments this means that in the light the animals were rarely close to the sound source.

### Methodological considerations

The tracking-free analysis allowed whole nights of every group to be analyzed without identities, at the cost of one main bias: stationary false detections are counted as still, which can mask light/dark differences in the still class and, in the groups of ten, where fewer animals were found in the dark, inflate dark stillness. Light/dark comparisons therefore rest mainly on the groups tracked with SLEAP or DeepLabCut.

The proofread identity tracks avoid these biases, but they required extensive manual correction at 2 frames/s and cover a single group of six animals, which limits sign tests to P ≥ 0.031. Further limitations are the small number of groups, mixed ages within some groups, and non-independent samples within nights, which make the P values of the tracking-free analysis approximate.

### Conclusions

Group-housed *X. laevis* tadpoles at stages 45–52 rest for much of the day and night and stay close to the container wall. How they distribute rest between light and dark depends on the group: most groups swam more in the dark and two rested more in the dark, whereas in two groups rest fell after lights-off, most strongly in a group of mixed size, and recovered later in the night. Swimming neighbors interrupted rest and starts of swimming spread between nearby animals without a leader, but these disturbances explained little of the lost rest, the animals did not make it up, and how often they occurred depended on the composition of the group rather than its size. Responsiveness to passing neighbors was not reduced in the dark. Whether this rest is sleep-like will require constant-darkness recordings to test circadian control, rest deprivation and rebound to test homeostasis, and stimuli that reliably elicit responses to test arousal thresholds, ideally in size-matched groups. A tracking-free method validated against pose estimation, combined with proofread identity tracks or identity-free measures from pose estimation, makes such multi-day experiments on groups of small animals feasible.

## Acknowledgements

The data in this study were acquired at The Grass Fellowship Laboratory at the Marine Biological Laboratory (MBL), Woods Hole, MA, with support from The Grass Foundation. Parts of this work (SLEAP tracking; DeepLabCut tracking) were carried out in two bachelor’s theses at the Technical University of Munich (I. Yeow, 2026, SLEAP tracking; K. Otba, 2026, DeepLabCut tracking). We thank Christophe Dupré for facilitating this study, Carlos Aizenman for providing the tadpoles, and Marko Horb and the National Xenopus Resource (NXR; RRID:SCR_013731) at the MBL for support.

## Author contributions

Conceptualization: J.M.O.; Methodology: I.H.W.Y., K.O., J.M.O.; Software: J.M.O.; Formal analysis: J.M.O.; Investigation: J.M.O.; Data curation: I.H.W.Y. (SLEAP model, tracking and identity proofreading of groups 6-A and 3-A), K.O. (DeepLabCut model and tracking of the 5-animal groups); Writing – original draft: J.M.O.; Writing – review & editing: I.H.W.Y., J.M.O.; Supervision: J.M.O.; Funding acquisition: J.M.O.

## Data availability

The MATLAB code for all analyses, tables and figures, with a script that reproduces them section by section, is available on GitHub (https://github.com/ondracej/tadpole-rest-code) and archived at Zenodo (version 1.1.1; https://doi.org/10.5281/zenodo.25530540). The pose-estimation results (SLEAP and DeepLabCut HDF5 files, including the proofread SLEAP identity tracks), the trained SLEAP and DeepLabCut models, the per-sample results of the tracking-free analysis, session tables, playback logs, earphone outlines and manual scores will be deposited in the G-Node Infrastructure (GIN; https://gin.g-node.org) on acceptance and are available to editors and reviewers on request. The raw videos are available from the corresponding author on request.

