## Supplementary Materials for "Rest, darkness, and disturbance by neighbors in group-living *Xenopus laevis* tadpoles"

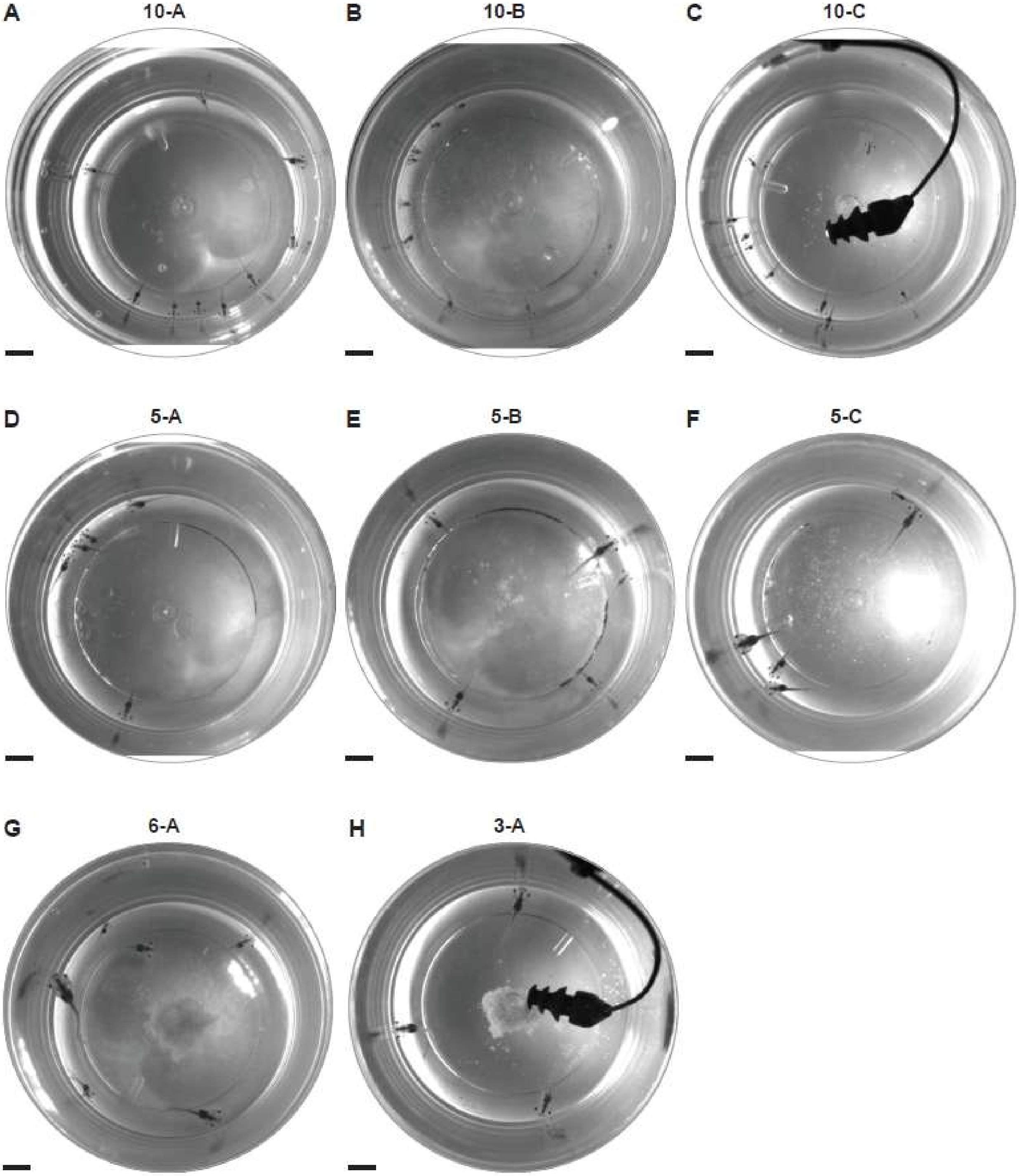


**Fig. S1. Example frames of each group.** One light-phase frame per group, as recorded (gray values unchanged), cropped to the jar and shown at a common scale. (A–C) Groups of ten: 10-A, 10-B, 10-C (with the earphone); (D–F) groups 5-A, 5-B and 5-C; (G) group 6-A; (H) group 3-A (with the earphone). Scale bars, 10 mm, calibrated from the 62-mm diameter ring molded into the container floor.

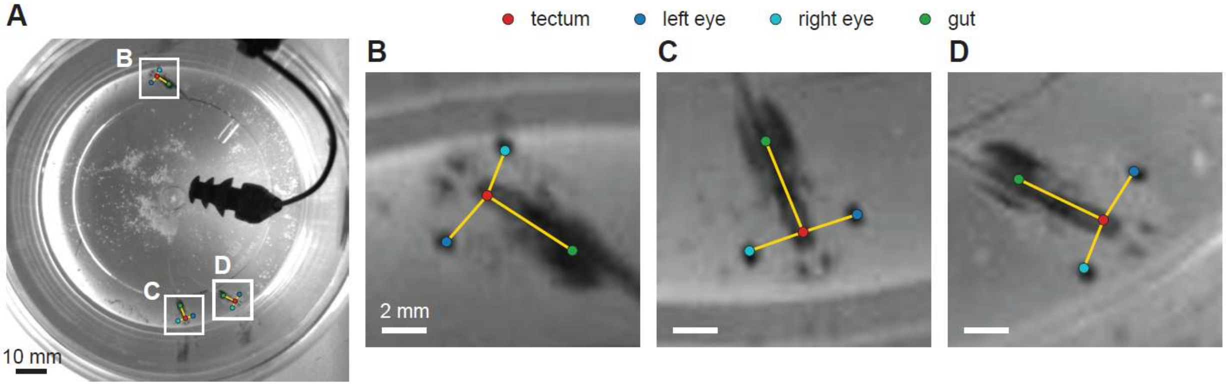


**Fig. S2 Body points tracked with SLEAP.** (A) Light frame of group 3-A (2 August) with the predicted points of the three animals. (B–D) The three animals enlarged: tectum, left and right eye, and gut, joined as in the SLEAP skeleton. Predictions are shown as stored, without correction. Scale bars: 10 mm (A), 2 mm (B–D).

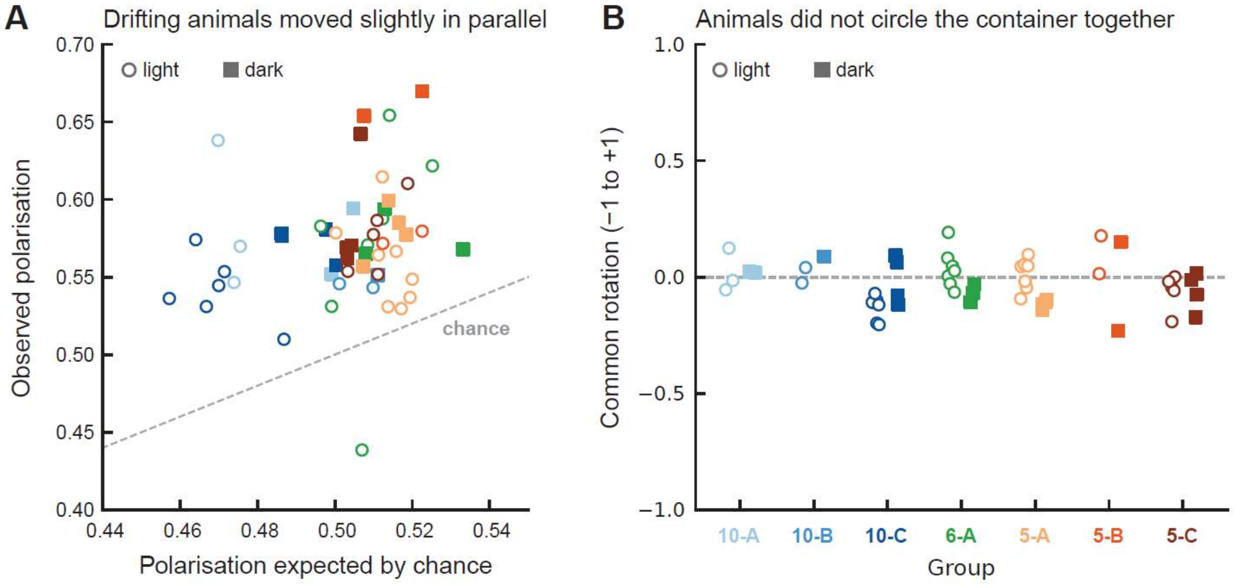


**Fig. S3. Coordination of drifting animals (tracking-free analysis, seven groups).** Each point is one recording session and phase (open, light; filled, dark) with at least 100 samples in which three or more animals drifted. (A) Polarization of the drifting animals' displacements (length of the mean unit vector) against the value expected for random directions; dashed line, equality. (B) Common rotation around the container center (+1, all drifting animals counter-clockwise; −1, all clockwise; 0, no common circling). Colors as in Fig. 2.

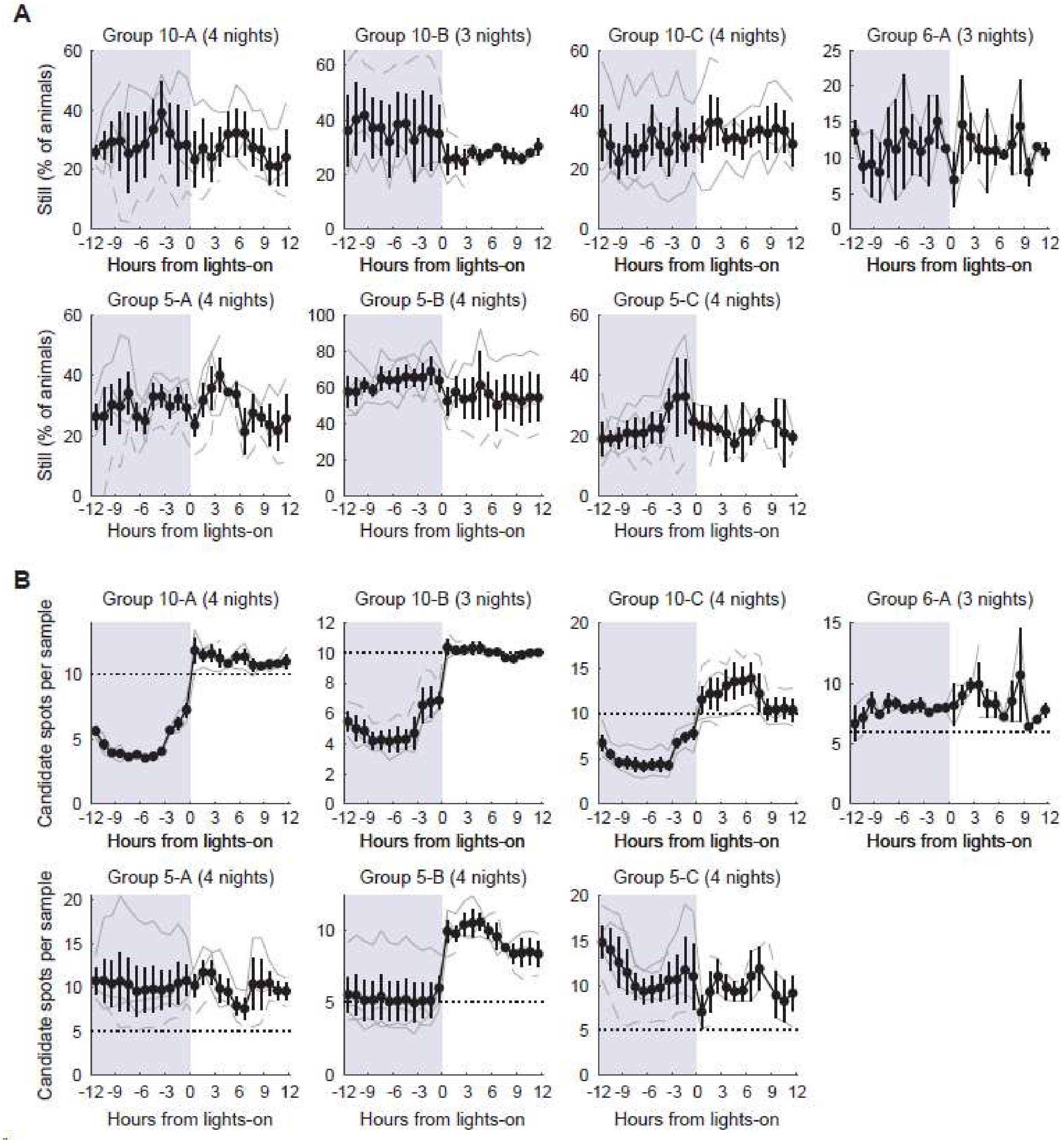


**Fig. S4 Still animals and detections across the night in seven groups (tracking-free analysis).** (A) Percentage of followed animals in the still class (less than 4 px of net displacement in 3 s) per hour, from 12 h before to 12 h after lights-on, for groups 10-A, 10-B, 10-C, 6-A, 5-A, 5-B and 5-C; each night is shown with the light phase of the following day. (B) Candidate spots per sample (dark spots detected before the cap at group size) for the same groups; the dotted line marks the number of animals in the group. Gray lines, single nights (dashed, the first night after the animals were placed in the container); black, mean ± s.e.m. across nights, shown for hours with at least two nights. Shading, dark phase. Number of nights per group is given in the panel titles. Note the different y-axis scales.

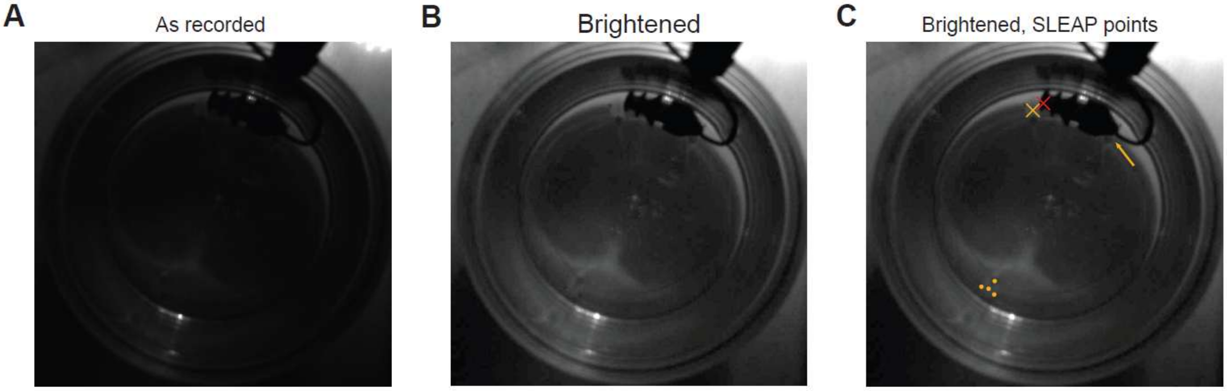


**Fig. S5. Detection at the earphone in the dark (group 3-A, 4 August, 02:59).** (A) Infrared frame as recorded. (B) The same frame brightened as for SLEAP tracking (gamma 1.8, contrast 1.5, brightness 0.21). (C) SLEAP points after the earphone filter (orange; one of the three animals) and detections removed by the filter (orange and red crosses): orange cross is a real animal resting at the edge of the earphone; the red cross is a false detection on the earphone itself. The third animal (orange arrow) rested under the far side of the earphone and was not visible. Because of such cases, the dark phases of 3–4 and 4–5 August were excluded from the earphone analysis (Table S8), and dark rest measured with SLEAP in this night is probably underestimated.

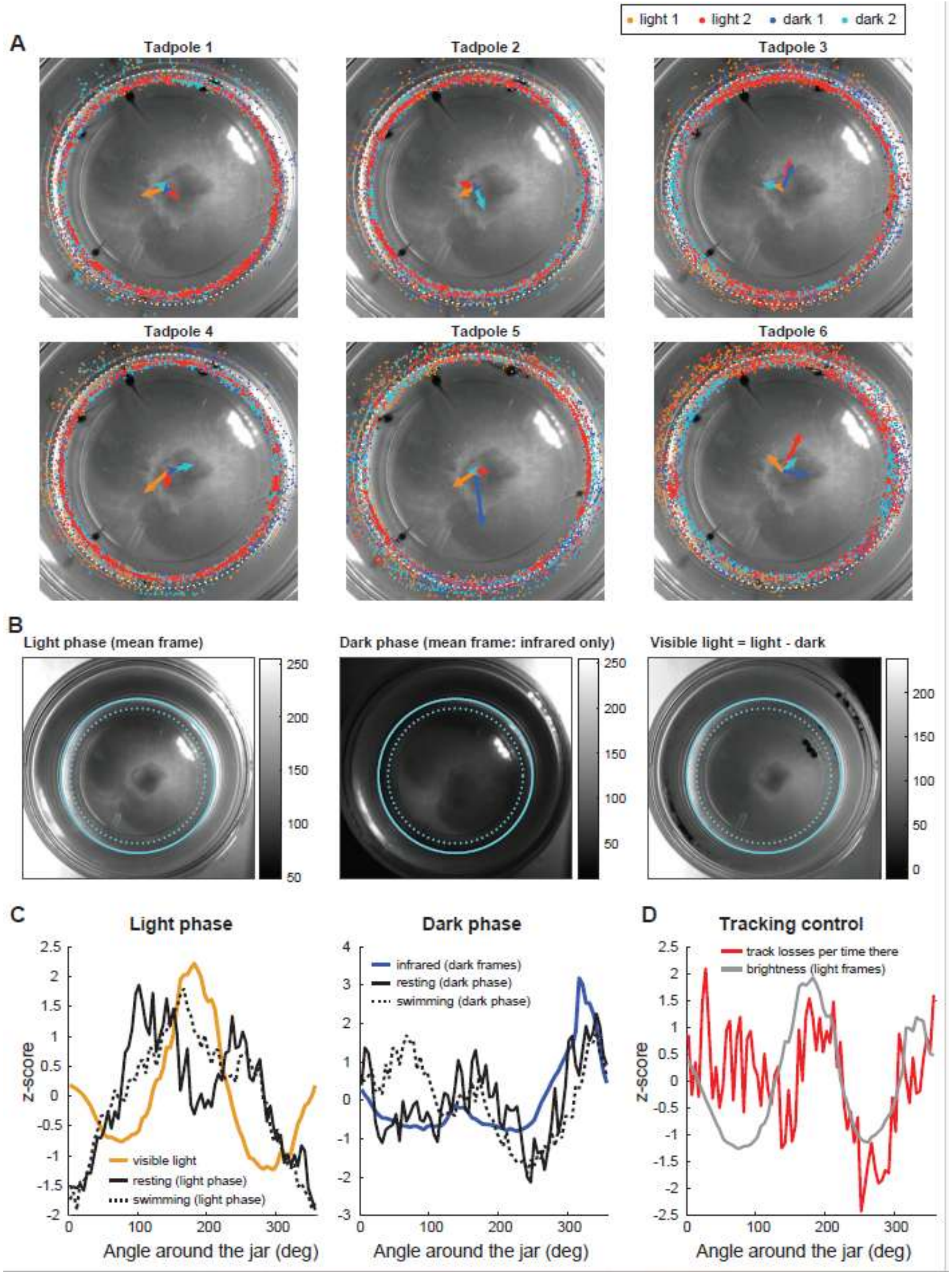


**Fig. S6. Rest places and light along the wall (group 6-A, first session, 23 July; proofread SLEAP identities).** (A) Positions of each of the six animals (track_0–track_5) while resting within 5 mm of the wall, on the video image, colored by period (orange to red, light periods; blue to cyan, dark periods). Lines from the center give each period's preferred direction of rest around the wall: direction, mean angle of the rest positions; length relative to the container radius, how concentrated rest was at that angle (R; full radius, always the same place; no line, evenly spread). (B) Mean light-phase frame, mean dark-phase frame (infrared only) and their difference, the visible light; solid circle, container wall; dotted circle, inner edge of the 5-mm wall band. (C) Brightness, rest and swimming in 5° sectors around the wall, as z-scores: visible light with rest and swimming in the light phase (left), and infrared with rest and swimming in the dark phase (right); angles run clockwise from the right of the image. (D) Tracking control: lost tracks per time spent in each sector, and brightness in light frames.

| Size rank | Group 5-B | Group 6-A | Group 5-A | Group 5-C | Group 3-A | Group 10-C |
|---|---|---|---|---|---|---|
| 1 (smallest) | 3.10 | 2.79 | 3.83 | 3.16 | 4.82 | 2.39 |
| 2 | 3.32 | 3.58 | 4.01 | 4.27 | 4.98 | 2.70 |
| 3 | 3.73 | 4.12 | 4.24 | 4.82 | 5.18 | 2.88 |
| 4 | 4.42 | 4.40 | 4.55 | 5.13 | – | 2.98 |
| 5 | 4.68 | 5.26 | 4.91 | 6.08 | – | 3.06 |
| 6 | – | 6.15 | – | – | – | 3.13 |
| 7 | – | – | – | – | – | 3.22 |
| 8 | – | – | – | – | – | 3.32 |
| 9 | – | – | – | – | – | 3.45 |
| 10 (largest) | – | – | – | – | – | 3.89 |
| Largest / smallest | 1.51 | 2.20 | 1.28 | 1.92 | 1.08 | 1.63 |

**Table S1. Body size within groups (eye-to-eye distance, mm; median per size rank).**

| Group | Tool | Recording (2019) | Duration | Identities | Used for |
| --- | --- | --- | --- | --- | --- |
| 6-A, session 1 | SLEAP | 23 Jul from 11:55 | 14.8 h; 4.3 h dark (first 3 h and last 1.7 h of the night) | proofread | per-animal rest, speed, interactions, wall following |
| 6-A, middle of night 1 | SLEAP | 23–24 Jul | about 7.2 h dark | not proofread | identity-free rest and approach test |
| 6-A, session 2 | SLEAP | 24 Jul from 19:17 | 5.9 h (3.0 h around lights-off, 2.9 h around lights-on on 25 Jul) | proofread | as session 1; validation of the tracking-free analysis (Table S4) |
| 10-C | SLEAP | 31 Jul 15:27 – 1 Aug 12:47 | 20.6 h; 11.9 h dark | not proofread | identity-free rest, earphone, playbacks |
| 3-A | SLEAP | 2 Aug 11:20–19:20 | 8.0 h light; 14:50–15:50 left out (6.3–6.7 h per animal) | proofread | per-animal rest, interactions, wall following (light only) |
| 3-A | SLEAP | 3 Aug 19:35 – 4 Aug 07:35 | 12.0 h; 10.6 h dark | not proofread | identity-free rest, dark vs. light |
| 5-A | DeepLabCut | 10 Jul 09:11–20:38 (first day) | 11.5 h light | not proofread | identity-free rest, body size |
| 5-B | DeepLabCut | 19 Jul 18:56 – 20 Jul 12:39 | 17.6 h; 11.9 h dark | not proofread | identity-free rest, body size, passes |
| 5-C | DeepLabCut | 25 Jul 12:08–16:08 | 4.0 h light | not proofread | identity-free rest, body size |

**Table S2. Recordings tracked with SLEAP or DeepLabCut.** Durations are the analyzed time; the group 5-A video continued in the dark until 22:35, but only 1.9 of the 5 animals were found per frame there, so its dark part was not used.

### Supplementary Methods

#### Clock time, light switches and video recovery

Clock time agreed with the light schedule to within 2 min in all but two sessions, whose start was therefore set from the light switches seen in the videos: one session of group 6-A (23 July), in which the file names gave a start 46 min too early and the first video was longer than the others, and one session of group 10-C (30–31 July). In addition, one converted video of group 10-A (5–6 July) incorrectly joined two different recordings made 7.7 h apart; it was split into two analysis videos at the join.

A 23-min darkening of the image during handling of the earphone (group 3-A, 2 August) and a 1-min darkening in group 6-A (24 July) were not counted as light switches. Unreadable video files were recovered without re-encoding, keeping all frame numbers.

#### SLEAP models: architecture, training and labeling

For animal groups 10-C, 6-A, and 3-A (see Table 1), we used SLEAP 1.6.6 to track animal positions. Here we used a skeleton of four points (tectum, left eye, right eye and gut, joined by edges from the tectum; Fig. S2) and a top-down approach: a centroid model anchored on the gut (Gaussian confidence maps, $\sigma = 2.5$ px) and the centered-instance model located the four points in 160-px crops around each centroid ($\sigma = 2$ px). Both were U-Nets (24 base filters, doubling per level, maximum stride 16, output stride 1) trained on full-resolution greyscale frames with rotation (±180°), scale (0.9–1.1) augmentation and gamma augmentation (0.25–1.60), Adam (learning rate $10^{-4}$, batch size 4), a reduced learning rate on plateaus and early stopping after 10 epochs without improvement. The current model was trained with the weights of the previous model version and used 415 labeled frames with 2,210 labeled animals (90% for training, 10% for validation): 87 frames of group 3-A (2 August; 50 light frames and 37 brightened dark frames) and 328 frames of group 6-A (including 95 brightened dark frames).

On the validation frames, the centroid model found 97% of the animals with no false detections (median centroid error 1.0 px, about 0.2 mm), and the centered-instance model placed the points with a median error of 0.7 px (95th percentile 2.2 px). We used scale augmentation because an animal's apparent size changes with its depth in the water. Frames for labeling were proposed by SLEAP's image-feature suggestions (principal components and k-means clustering), so that they covered the range of poses, and the models were refined in rounds of prediction and correction (human-in-the-loop) until the mean instance score exceeded 0.75. This model was employed to label the light sessions of these groups. The model used for the light session of group 3-A (2 August) also predicted two tail points (tail base and tail mid), which were not used.

#### SLEAP tracking of single nights

Group 10-C, night of 31 July

A new model was trained as the existing model for 6-A identified fewer than half of the tadpoles present. Thus, a new model was trained using the frames from group 10-C (32 frames), with the same settings as the model above. The dark videos of this night were brightened with FFmpeg (gamma 1.6, contrast 1.5, brightness 0.15). A maximum of ten tadpoles were kept per frame and linked to at most ten tracks (local-queues-tracker).

Group 6-A, nights of 23–24 July

The dark videos of this night were brightened with FFmpeg (gamma 1.5, contrast 1.5, brightness 0.2). At most six instances were kept per frame and linked to at most six tracks.

*Group 3-A, night of 3–4 August*

The dark videos of this night were brightened with FFmpeg (gamma 1.8, contrast 1.5, brightness 0.21) and tracked with a peak threshold of 0.1, lower than the default, to recover animals resting at the dim wall; at most three instances were kept per frame and linked to at most three tracks (local-queues tracker). Detections with an instance score below 0.65 within 8 mm of the earphone were removed, because most of them were false detections on the earphone itself; animals at or under the earphone are therefore underrepresented in this night. Identities were not proofread for this night, so only identity-free measures are reported for it.

#### SLEAP - Identity checks

*Group 6-A*

Proofread track numbers were taken as identities throughout a session. Two independent checks were applied to every video: body size (median tectum–gut distance of each track) and position continuity (an animal's distance between the end of one video and the start of the next). Because an animal that swims tilted (e.g., with its head down and tail up) often appears shorter from above, swaps suggested by size were not applied automatically. Instead, every video in which sizes suggested a swap was checked by eye by the person who had proofread the tracks. This confirmed one exchange of track names, which was corrected, and revealed that in two other sessions, one animal swam tilted head-down for much of the video, which shortened its apparent length; tadpoles of these stages hold a head-down posture of about 45° in still water (Simmons et al., 2004). Identities were matched between the two sessions by track number; five of the six animals measured 8–20% larger in the second session and the largest stayed the same.

*Group 3-A*

One light session of group 3-A (2 August from 11:20; 8.0 h, ending before lights-off) was tracked in the same way, with identities proofread by hand. The time from 14:50 to 15:50, when the earphone was handled, was excluded, leaving around 7.0 h of the session remaining, of which each animal was tracked for 6.3–6.7 h.

#### DeepLabCut model: labeling and training

For one night of group 5-B and for light-phase recordings of groups 5-A and 5-C (Table S2), the eyes, tectum and gut of all animals had been labeled using multi-animal DeepLabCut 3.0. The network (ImageNet-pretrained ResNet-50, PyTorch engine, DeepLabCut 3.0.0rc13) was trained on frames in which K.O. had marked four points per animal (left eye, right eye, tectum and gut; five animals per frame) in napari. Frames to be labeled were chosen by k-means clustering of the video images. Points that could not be placed reliably, in overlapping, rotated or poorly visible animals, were left unmarked; and 95% of the frames were used for training.

The model was refined in several rounds in which outlier frames, selected by the jump criterion through DeepLabCut's Python interface, were corrected, added to the training set, and the network was retrained. The model used here (iteration 2, snapshot 110) had been trained on

624 frames from 34 videos. Points were assembled into animals with the skeleton method, without DeepLabCut's identity network, which could not tell the animals apart. Animal labels were not proofread and changed between animals within and between videos, so per-animal analyses were not possible.

#### Identity-free rest: controls

Two checks were applied. First, to test whether lower rest in the dark came from animals missed in dark frames, rest was recomputed from only those frames in which at least k animals were found (k = 4–6 of 6 in group 6-A; 7–10 of 10 in group 10-C). Second, recovery of rest through the night (groups 6-A and 10-C) was summarized as the first fully dark hour in which rest had regained half of its drop at lights-off; the drop was measured from the mean of the (up to) four fully light hours before lights-off to the lowest of the first four fully dark hours, and clock hours that contained a light switch were left out.

#### Tracking-free analysis: excluded areas

Large fixed dark objects (speaker and cable: darker than 0.45 of median brightness, ≥ 800 px, grown by 12 px) were excluded automatically, unless they would have covered more than 15% of the container, which indicated uneven illumination rather than an object. In addition, areas with fixed false detections were drawn by hand once per camera position on the pooled detections of all sessions filmed from that position (spots detected in ≥ 15% of a phase's frames were highlighted). False detections were usually related to features of the container, such as uneven illumination or light reflections. Sessions sharing a camera position were identified from their mean images (cross-correlation of edge images), and small camera shifts were applied to the container circle and the excluded areas.

#### Scale and image calibration

Pixel size in the plane of the container floor, where the animals were normally swimming, was measured from an image of a calibration grid under the container bottom (20-mm grid; 4.97 px per mm), with the grid period refined from the autocorrelation of the brightness profile along the drawn lines and confirmed with a molded ring of 62 mm diameter on the container floor (4.95 px per mm). The container's inner diameter estimated from the tracks, 80.1 mm, matched the measured 79–80 mm. The camera position changed twice during the study (from 24 July and from 4 August 12:35). To follow these changes, the outer edge of the container rim was marked in one frame of every session (4–8 points, least-squares circle). Because the rim is nearer the camera than the floor, its apparent size changes more than that of the floor when the camera moves; the change in floor scale was 0.54 times the change in rim size, fitted to the 62-mm ring measured at three further camera positions (each within 0.7% of the fit). This gave 4.96–4.98 px per mm up to 23 July, 5.03–5.08 from 24 July and 5.13 from 4 August; each session was analyzed with its own scale. Only values in millimeters depend on the scale; the tracking-free analysis worked in pixels.

#### Interrupted rest: robustness and identity-free calibration

##### *Robustness of the light/dark difference*

The light–dark difference in waking (see Results section “Neighbors interrupt rest in light and dark”) was checked with other criteria. Counting approaches up to 10 mm gave the same result (1.73 and 1.59 times the expected number; 0.55 vs. 0.41 woken beyond baseline, five of six animals), with the effect weakening beyond 7 mm (0.29 and 0.33). A stricter criterion (approach within 3 mm, wake = moving more than 4 mm) gave a smaller and less consistent difference (0.42 vs. 0.33 pooled; three of six animals).

To calibrate the method, it was also applied to the identity proofread sessions of group 6-A with the labels ignored. It reproduced the effect of passes in group 6-A (1.3 times the expected number of moves; 1.4 times in the first session, also when the middle of the first night was analyzed alone, and 1.2 and 1.0 times in the dark and light of the second session, not significant), but not its light–dark difference, so the identity-free test was not used to compare light and dark. Whether passes followed rest through the night was tested with Spearman correlations over fully dark clock hours, between hourly rest and passes per animal-hour and per resting animal-hour.

#### Body size without identities

Without identities, the animals detected in a frame were sorted by eye distance, and the median over frames was taken for each rank (smallest, second smallest, and so on), using frames sampled evenly through the recordings in which all animals were detected (group 5-B: 20,000 frames; group 6-A, session 1: 71,746 frames). In groups 10-A and 10-B, which were not pose-tracked, both eyes of every animal were clicked by hand in four light frames, two from early and two from late in each session (group 10-A: 6 and 8 July; group 10-B: 14 and 17 July; all 10 animals in every frame), the scale was taken from the container floor, and the animals were ranked in the same way. In group 5-B, the same procedure gave the same size ratio as DeepLabCut (1.48 vs. 1.51) but 5–9% larger eye distances, so the hand values were multiplied by 0.93.

#### Wall definition

The inner wall of the container was located from the tracks themselves: the animals' positions formed a dense ring along it. The container was divided into 72 sectors of 5° around its center, and in each sector the wall was placed where the density of positions fell to 20% of its peak on the outer side of this ring. A circle was fitted through these points by least squares. Fitting the outer edge of the ring, rather than the outermost positions, kept occasional points outside the glass (e.g., animal reflections) from moving the position of the wall outwards. In group 6-A the container did not move between the two sessions (centers fitted to single videos agreed within 2 mm), so the wall fitted to the first session was used for both; in group 3-A the wall was fitted to its light session in the same way. For the tracking-free positions of all eight groups, used only for the near-wall share, the wall center was fitted per session in the same way and its radius set to the median of the group's session fits (37.3–42.1 mm), because the container's size did not change, whereas single sessions could give a larger radius where detections outside the water (rim, reflections) or animals swimming high along the wall widened the ring of positions.

#### Circling, rest places and light along the wall

Whether animals circled in the same direction at the same time was tested in every sample in which at least two animals were swimming along the wall (within 5 mm of it and faster than the rest threshold). We measured the share of these samples in which all of them circled the same way (clockwise or counterclockwise). Chance level came from shifting each animal's direction timeline (except the direction of the first one), by a random 5–30 min, 200 times; P was the share of shifted values at least as high as the observed one.

##### *Rest places - using proofread identities*

For each animal of groups 6-A and 3-A, the angles of its rest positions at the wall gave a preferred rest place (direction of the mean vector) and its concentration (vector length $R$; 0 = rest spread evenly around the wall, 1 = always the same spot). Each session was divided into periods at the light switches and at tracking gaps longer than 30 min (e.g. light, early dark, late dark, light). The preferred place was compared between consecutive periods and between non-adjacent periods of the same phase, which serve as controls for drift over time. P values came from shuffling 10-min blocks of rest between the two periods (statistic: distance between the two mean vectors).

##### *Light along the wall*

To test whether animals chose rest places by light, we measured the light pattern along the wall. The camera recorded both near-infrared and visible light, and the infrared illumination was on throughout. The mean of 40 dark-phase frames therefore shows the infrared pattern alone, and the light-phase mean minus the dark-phase mean shows the visible light, including its reflections on the water. Brightness was measured in 5° sectors of the near-wall band (within 5 mm of the wall) and correlated with the share of rest and of swimming in each sector. P values came from rotating the animals' profile around the container, which keeps its shape but breaks its link to the light pattern. Within a group, sessions were combined by averaging their correlations, with each session rotated independently. Groups 6-A (first session) and 10-C (positions without proofread identities), the two groups tracked by SLEAP in the dark, were combined by Stouffer's method: each group's two-sided P was converted to a z-score, given the sign of its correlation, and the z-scores were summed and divided by $\sqrt{2}$. As a check that the result was not caused by tracking, the number of lost tracks per sector, relative to the time spent there, was also correlated with brightness. Group 3-A was tracked in the light only and could not enter this test.

#### **Novel object and earphone**

##### **Novel objects**

In one session of group 10-C (31 July), the earphone used for playbacks was lowered into the container 45 min after the start of recording (at 16:12) and hung motionless from minute 46.3 min onwards (at 16:13); the 'after' period was counted from that timepoint. Its position and size were found from the difference between frames before and after placement. The whole session (31 July 15:27 to 1 August 12:47; 20.6 h tracked) was tracked with SLEAP; identities were not proofread, so all measures were pooled over animals. Dark videos were tracked on brightened frames; the two videos that contained a light switch (003 and 009) were tracked in two parts, split at the switch, and joined, with the frames cut out at the switch (about 1 min) left empty. We compared the share of time spent within 10 mm of the object's edge, and on the 40° stretch of wall next to it, between the 45 min before placement and the period from 30 min after placement to the end of the first tracked video (43 min), and in the rest of that afternoon (16:44–19:27) and the next morning (09:27–12:47), with positions pooled over animals, and used the first versus second half of the period before placement as a control for drift. Rest, speed, time near the wall, center crossings and the share of rest spent near the object were compared per animal between the period before placement and the light phase from 30 min after placement. Detection was compared between the same periods. In the tracking-free analysis, the share of detected animals away from the wall was compared in 20-min blocks, with the preceding session as baseline.

*Earphone in light and dark*

In group 3-A the earphone stayed in the container throughout the recordings (until 7 August, 09:45) and drifted slightly between and within videos (most likely due to the movement of the larger animals). Its outline (body and cable) was drawn by hand on the first frame of each session and wherever automatic matching failed; on the first and last frame of every other video it was located automatically by normalized cross-correlation of gradient images within ±40 px ($r \geq 0.6$), which needed 2–4 hand outlines per session. Each outline applied to the half of the video nearest its frame. In every 30-s sample of the tracking-free analysis, animals 3–12 mm from the outline were counted as near the earphone (closer animals can be hidden by the mask around dark objects). The expected share was obtained by turning each detected position around the container center in 10° steps, which keeps each animal's distance from the wall, and so its wall following, but randomizes its angle; turns that landed on the earphone were discarded. Observed/expected ratios were computed per session and phase, weighted by hours; two sessions with fewer than 200 samples were excluded, as was the earphone handling on 2 August (14:50–15:50), during which the image darkened for 23 min. To test whether the mask hid animals next to the earphone, the analysis was repeated with the zone 6–15 mm from the outline. The same analysis was applied to group 10-C from the placement of the earphone (31 July, 16:12). For 31 July–1 August it was also applied to the SLEAP positions (every 1 s, same outlines), which include animals in contact with the earphone. As a control for the place itself, its first outline was placed at the same position relative to the fitted wall in the three sessions before placement (29–31 July, 43 h; ‘phantom’ earphone).

### Supplementary Results

#### Tracking-free detection and validation

With thresholds calibrated to at most one false detection per frame, the tracking-free analysis found 65–100% of hand-marked animals in light frames of all sessions. In the dark, it found 68–100% in the 5-animal groups and 67–83% in group 6-A, but only 40–60% in groups 10-A, 10-B and 10-C, where on average about 4–7 of the 10 animals were followed per sample, compared with about 9–10 in the light, and 7–73% in group 3-A.

A light or dark phase of a session was analyzed only if detection found at least 40% of hand-marked animals; this excluded two nights of group 3-A (3–4 and 4–5 August; 7%). Because about one false detection per frame was accepted in every session, false detections make up a larger share of the detections where fewer animals are found, so the still fraction in the dark is probably overestimated in the 10-animal groups.

In the 3 h around lights-off for which SLEAP positions were available (group 6-A, 24 July), SLEAP located 5.4 (dark) and 5.7 (light) of the 6 animals per frame (Table S4). Our method detected 75% and 71% of them. Animals were detected equally often whether SLEAP classed them as still or as moving (still 78% vs. swimming 70% in the dark), so missed animals were not predominantly the resting ones. For animals followed by both methods, movement classes agreed in 83% (dark) and 84% (light) of cases; agreement was 78–88% for still, drifting and swimming, and lower for in-place movement (49–82%), largely because the small jitter of SLEAP body points turned some still animals into in-place movers.

The still fraction we report was close to the value obtained when every SLEAP animal was followed in the dark (9% vs. 8%) but higher in the light (14% vs. 9%), consistent with the stationary false detections being counted as still.

#### Swimming and stillness in light and dark

In order to understand the movement patterns of the animals in the light and dark phases, each tracked animal was assigned to one of four classes: swimming, moving/(fidgeting) in place, still, or drifting (see Table S3 for definitions). The still class was strictly defined as less than 4 px of net displacement in 3 s.

In all groups except 5-B, fewer than half of the followed animals were usually still at a given moment, and this was true for both the light and the dark phases (Table 2; exceptions: 10-B, dark of 14 July, 61%; 10-C, light after 1 August, 54%); group 5-B was still most of the time (53–75%) and swam very little (7–18%).

In 16 of 21 nights with at least 2 h of each phase, swimming was more common in the dark than in the light phase that followed (Fig. 2A). This was true for every night of groups 10-A, 10-C, 6-A, 5-A and 5-C, for one of three nights of group 10-B, and in none of the three nights of group 5-B.

The still class showed no consistent difference between dark and light phases: it was higher in the dark in 8 of these 21 nights, equal in 2 nights, and lower in 11 nights (Fig. 2B); most differences were small. Stationary false detections are counted as still, and in the validated session they raised the still fraction more in the light than in the dark (Table S4), so the still class is less sensitive to light/dark differences than the individual animal tracks (see Results section “Rest of individual animals in light and dark”).

Fewer animals were followed in the dark in all groups (3.4–6.4 per sample), so dark values rest on smaller samples.

At lights-on, swimming increased abruptly in group 10-C. In all seven groups, drifting animals moved slightly more in parallel than expected for random directions (polarization 0.44–0.67 vs. 0.46–0.53 expected; above chance in 52 of 53 session phases with at least 100 samples), without common rotation around the container (mean rotation −0.23 to +0.19) or movement of the container (median shift $< 0.01$ px; Fig. S3).

#### Rest across the night

Across the night, the still fraction rose in most groups (Fig. 2C; single group ranges in Fig. S4A), and more animals were still in the last 3 h of darkness compared to the first 3 h of darkness when pooled over nights (Fig. 2D; 5 of 7 groups: 5-C: 19% vs. 31%; 5-B: 60% vs. 67%; 10-A, 10-C and 6-A: by 2 percentage points; group 3-A, which was scored manually, is described below). The still fraction was similar in group 5-A (31%) and was lower in group 10-B (43% vs. 39%). The still fraction was lower in the following light phase compared to the last 3 h of darkness in six of seven groups (all except for group 10-C).

Within single nights with at least 3 h of darkness (25 of 26 nights), the still fraction rose significantly in 14 and fell in 4 (one each in groups 10-B, 10-C, 5-A and 5-C; Table 2). Every group except 10-B had at least one significant rise in the still fraction, and the first night after placement in the container showed no consistent pattern (two rises, one fall, three without a trend; in group 6-A only 2 h of that night were recorded). These P values treat every animal in every sample as independent and are therefore approximate; the consistency across nights and groups is the more reliable measure. In the 10-animal groups, fewer candidate spots were detected in the middle of the night (3.5–4.6 per sample, against 5.5–6.8 in the first and 6.9–7.8 in the last hour; Fig. 2E, Fig. S4B), so their late-night values rest on more animals than their mid-night values; in groups 6-A and 5-B, detection stayed stable through the night (6.8–8.4 and 5.0–6.0 spots per sample).

#### Quiet rest in group 3-A

Group 3-A, scored by hand because visibility was poor (Fig. S5; see Methods section “Blind manual scoring (group 3-A)”), showed the same rise across the night as the other groups, but only in its last scored night (Fig. 3, black line): quiet rest (no visible movement; the manual counterpart of the still class) rose from 11% in the first 3 h to 29% in the last 3 h before lights-on (4.4 days after placement; trend $P = 0.037$), whereas in its earliest scored night (1.4 days after placement; Fig. 3, gray line) it stayed at 0–4% throughout.

Across all scored clips, animals were quiet in 11% of scorings in the dark, 6% in the light and 7% in light clips degraded to dark-phase quality (Table S5). Degraded light did not differ from real light ($P = 0.55$) but differed from real dark ($P = 0.037$), so poorer visibility does not explain the higher quiet fraction in the dark. This dark excess came from the latest night: quiet rest in the dark was 2% (3/126 scorings) at 1.4 days in the container, 6% (3/54) at 2.4 days and 19% (35/180) at 4.4 days, while degraded light clips from the same sessions stayed at 6–8%.

#### Rest across days in the setup

In the three groups recorded from placement in the container to over four days (10-A, 5-A and 5-C), stillness rose from day to day in both the light and the dark: in the light from 4–12% on the first day to 29–41% on day 3 or 4, and in the dark from 12–18% in the first night to 34–42% in the third or fourth (linear regression across days, significant in group 5-A in the light, +7.5 percentage points per day, $P < 0.001$, and in group 5-C in light and dark, +5.3 and +7.3 percentage points per day, $P = 0.004$ and 0.015). Swimming fell correspondingly in all three groups, in the dark from 37–61% in the first night to 19–30% in the third or fourth, and in the light from 35–70% on the first day to 10–16% on day 3 or 4.

Group 10-A was recorded from the moment it was placed in the container (5 July, 12:28) for four days, with 7.7 h missing on the first evening (14:27–22:06; see Methods). On the first afternoon the animals swam 70% of the time. Adding fresh food on day 3 (8 July, ~10:00) did not change rest: 39–45% of the animals were still in the 1.5 h before and 38–49% in the hours after, against 14–34% at the same clock times on the previous day. Compared with the light phase that followed (Table 2), stillness in the dark was slightly lower after the first night (12% vs 15%), higher after the second (30% vs 22%) and equal after the third (42% vs 41%). Within the night, stillness rose towards morning in the second and third night (from ~20% to 45–50%; trend $z = +2.6$ and $+15.5$; Table 2) and in the 4 h recorded of the fourth ($z = +6.9$), but not in the first ($z = -1.9$). In this group, however, only 40–45% of the animals were detected in infrared light (4.4–4.8 per sample, against ~11 in the light including about one false detection), so its dark values are provisional.

Group 10-B, recorded starting 2 h after placement in the container, was the exception: its stillness fell over the days, in the light from 47% to 26% (−10 percentage points per day, P =

0.035) and in the dark from 61% to 23% ($P = 0.29$), while swimming rose from 27% to 44–59%. In this group, however, fewer than half of the animals were detected in the dark (4.1–6.6 of 10 per sample), and it showed almost no ‘in place’ movement (1–6%, against 10–30% in the other groups), so its class fractions may not be directly comparable with those of the other groups.

Changes across days were not consistent between groups. In group 10-C, the still fraction first fell and then rose (dark: 23%, 15%, 30% and 48% at 0.6, 1.6, 2.6 and 3.6 days; light: 34%, 31%, 21%, 40% and 53% at 0.2–3.9 days), but the rise coincided with two changes of camera position and exposure (possible confound with the experimenter in the room).

In group 6-A, the still fraction did not increase (light: 26%, 9%, 14% and 8% at 0.2–2.9 days; dark: 16% and 7% in the two full nights); the high value on the first day came from the hours immediately after the animals were placed in the container.

In group 3-A, quiet rest in the dark increased from 2% (1.4 days) and 6% (2.4 days) to 19% (4.4 days). The tracking-free analysis was not used for this group: with only three large, translucent animals it found far more objects than animals in several nights (up to 15 per sample), its still fraction was higher than with SLEAP (2 August: 35% vs. 9% in the dark, 24% vs. 16% in the light), and in two nights (3–4 and 4–5 August) it found only 7% of hand-marked animals in the dark.

SLEAP tracks of the first of these nights (3–4 August, 1.4 days in the container; Supplementary Methods) showed the same direction as the manual scoring of that night (quiet in 2% of dark clips vs. 6% of all light clips): identity-free group rest was 54% in the dark and 67% in the light of the same recording, and 59% in the dark when only the three best-detected dark videos were used. Because animals at or under the earphone were often missed (Fig. S5), and gaps in detection shorten rest bouts, these dark values are probably underestimates.

#### Rest of individual animals

When individual animals of group 6-A were followed with proofread SLEAP identities (Fig. 4A), every animal rested less in the first hours of darkness than in the light in both sessions (12 of 12 animal-sessions; Table 3). Rest took 45% and 44% of the time in the dark versus 60% and 64% in the light (Fig. 4B), and mean speed rose from 4.2–4.6 to 5.6–5.7 mm/s. There were fewer rest bouts in the dark (136–147 vs. 178–212 per hour), and rest also ended more readily (see Results section “Lower amount of rest in dark is not due to neighbor interruptions”). The median bout lasted about 6 s in both phases, but long bouts were rarer in the dark. This result held for every rest threshold from 0.6 to 5 mm/s (6 of 6 animals each, first session); only at 10 mm/s, where slow swimming counts as rest, did it weaken (for 5 of 6). The speed distribution explains this robustness: in the light, most samples fell in the slow mode near 1 mm/s, whereas in the dark most fell in the swimming mode near 7 mm/s (Fig. 4C).

Most rest was spent in short bouts. In the comparison of the light with the first hours of darkness, rest in bouts of at least 30 s took 11% of the time in the light and 7% in the dark and was still lower in the dark in 11 of 12 animal-sessions (sign test, $P = 0.006$), but bouts of at least 1 min took only 3% and 2% of the time and did not differ (7 of 10 animal-sessions lower in the dark, $P = 0.34$). When the whole tracked dark phase of the second session was included, long bouts were if anything more common in the dark (bouts of at least 1 min: 7% vs. 3% of the time), in line with the recovery of rest late in the night, but not consistently across animals (5 of 6 animals higher in the dark, $P = 0.22$).

In the second session of group 6-A, tracking also covered the last 1.2 h of the night and the first 1.7 h after lights-on. By the end of the night, rest had returned to the level of the evening light (60%, against 64% in the evening and 44% in the first hours of darkness; higher than in the first hours of darkness in all six animals; Fig. 4D). Late-night rest was also more consolidated: the median bout lasted 9.9 s, against 6.4 s in the first hours of darkness (longer in all six animals, $P = 0.031$) and 6.0 s in the evening light (Fig. 4E), and the longest bouts reached 3 min. Over the whole second session, rest was therefore no longer lower in the dark (55% vs. 48%). In this group, rest was reduced in the first hours of darkness, not throughout the night. The middle of this night was tracked only without proofread identities (Fig. 4F, 'not tracked'), so it is described by the identity-free measure (Fig. 5).

At lights-off in the first session, speed rose from 4.1 to 9.8 mm/s (higher in 5 of 6 animals, $P = 0.22$) and rest fell from 59% to 22% (Fig. 4F). Speed kept rising for about 3 h, from about 5 to 8 mm/s, and was back at light-phase levels (about 4 mm/s) in the last 1.7 h before lights-on. In the second session, rest also fell after lights-off (44% to 21%), but speed hardly rose, because the animals were already swimming more than usual in the 10 min before the switch. Lights-on was also followed by a burst of swimming in both sessions: speed rose from 4.6 to 9.8 mm/s and from 2.6 to 10.7 mm/s, in all six animals both times ($P = 0.031$), peaked at about 11 mm/s and declined over about 1 h, while rest fell from 51% to 35% and from 68% to 33%.

Like group 6-A, group 10-C rested less after lights-off, but its rest recovered through the night (Fig. 5). Its SLEAP tracks (identities not proofread) cover the whole session (31 July–1 August, 20.6 h, including 11.9 h of darkness). Hourly rest fell from 79% in the last hours of light to 36–39% in the first 3 h of darkness, rose steadily (half of the fall regained about 6 h after lights-off) to 59–62% by 9–10 h after lights-off, and returned to 70–76% after lights-on. As in group 6-A, lights-on set off a burst of swimming (higher speed after the switch in all ten animals tracked across it; $P = 0.002$). Over the whole night, 12 of 13 animal tracks rested less in the dark than in the light (40% vs. 53%; $P = 0.003$), and 10 of 13 had shorter rest bouts, the other 3 equal ones (median 4.2 vs. 5.1 s; $P = 0.002$). Identity-free group rest was 58% in the dark and 76% in the light (Table S6). Detection was poorer in the dark (a median of seven of ten animals per frame, against nine in the light), but the difference remained at 16–19 percentage points when only frames with at least 7, 8 or all 10 animals were counted, so it was not caused by missed animals.

In the light, the three large animals of group 3-A rested more than those of group 6-A (73–79% vs. 60–64% of the time), in bouts with a median of 7.5–8.1 s (longest 213 s) and moved more slowly (2.8 vs. 4.2–4.6 mm/s).

In group 6-A (first session), animals tended to rest at the same time: the time two animals rested together exceeded the expectation for independent animals by a median of 10% in the dark and 6% in the light (shifted timelines: 1%), and all 15 pairs were above their null distribution in both phases. Resting animals did not gather: mean distances when all animals rested (49 mm) were similar to those at other times (47–50 mm).

In group 3-A (light, 2 August), animals also rested at the same time more often than expected for independent animals, but by less (median 3%; shifted timelines 0%); all three pairs were above their null distribution. Resting animals did not gather in this group either (mean distance 52 mm when all animals rested, 46 mm when all moved, 51 mm overall).

#### Identity-free rest in groups 5-B and 6-A

The same measure gave much less rest in group 6-A, and in the opposite direction: 41–43% in the dark and 56–59% in the light, in both sessions. Over the whole first night, rest in group 6-A fell within 2 h of lights-off from 50–64% to 33–37%, stayed at 33–38% from 2 to 9 h after lights-off (39% over the 7.2 h of the middle of the night, tracked without proofread identities) and rose to 48–56% only in the last 2 h before lights-on (Fig. 5). It regained half of its fall only about 10 h after lights-off, against about 6 h in group 10-C. Counting only frames in which all six animals were found changed the dark–light difference by less than one percentage point (−15.4 vs. −15.7). Group 10-C lay between the two groups (58% in the dark and 76% in the light) and recovered gradually through the night (see above).

The tracking-free analysis of the whole 5-B recording (17–21 July, four nights; all light switches seen within 1 min of the schedule) also showed more rest in the dark: stillness was higher in the dark than in the preceding light on the first three days (55% vs. 36%, 53% vs. 33% and 73% vs. 52%) and equal on the fourth (74% vs. 75%). It rose over the days in the setup, in the light from 33–36% on the first two days to 75% on the fourth, and in the dark from 53–55% to 73–74%.

Within the night, stillness rose towards morning in the second and third night (trend $z = +5.9$ and $+11.0$) but not in the first and fourth ($z = +1.3$ and $0.0$); pooled over nights it rose from 60% in the first 3 h of darkness to 67% in the last 3 h. In this recording the dark detection was 3.5–4.6 of 5 animals per sample, whereas in the light 9–15 candidate spots were found per sample for 5 animals; only the five darkest were analyzed, so faint extra spots were discarded, but a stationary one can take the place of a missed animal and is then classed as still. The light values may therefore be slightly inflated, which would make the light/dark differences, if anything, larger.

#### Neighbors interrupt rest

After being approached by a neighbor, the previously resting animal frequently moved away (defined as moving more than 3 mm within 5 s). This occurred for 73% of the passes in the dark and 64% of the passes in the light, compared to the control values of 44% and 42% (for resting animals with no other animal within 10 mm). Allowing for how long the animal had already rested, this was 1.64 times (dark) and 1.52 times (light) the expected number (one-sided Poisson test, both $P < 10^{-24}$; Fig. 6A–C). In order to control for the cases where the pass path crossed the resting animal's spot, which might cause an identity swap that could mimic waking, we recalculated the moving behavior when these passes were left out (1.60 versus 1.64 times expected in the dark, and 1.48 versus 1.52 times expected in the light).

The effect was found in every animal and was stronger for closer passes. Counting only the moves beyond those expected without a pass, the passes that were very close (< 2 mm) woke 62% (in the dark) and 52% (in the light) of the resting animals that would otherwise have stayed still, and passes at 3.5–5 mm woke 47% (in the dark) and 34% (in the light).

Passes tended to wake resting animals more often in the dark than in the light (share of animals woken beyond baseline 0.58 vs. 0.39, mean of animals) and was higher in the dark in five of six animals, but this difference was not significant ($P = 0.22$, sign test). The difference arose from passes at more than 2 mm – for the closest passes (< 1.2 mm), light and dark did not differ (0.49 vs. 0.48).

Animals that had rested longer were not consistently harder to wake. We checked this for 3 different resting time ranges: 3–10 s, 10–30 s and 30–120 s (Fig. 6A). In the dark, 53%, 55% and 39% of animals that had rested were woken beyond baseline, and these values were a bit lower in the light (40%, 36% and 33%).

In group 3-A, close approaches were rare because the three animals usually stayed far apart (mean nearest-neighbor distance 39 mm). Still, after the 71 approaches by a neighbor, the resting animal moved away in 52% of cases, compared with 27% at baseline (1.9 times the expected number; $P = 0.0002$), in all three animals. The share woken beyond baseline (0.34) was close to that of group 6-A in the light (0.39). The result was unchanged when 3 approaches were left out to control for path crossing that could mimic waking (68 approaches total, 1.9 times expected).

In group 5-B, where the DeepLabCut identity labels were not proofread, we asked the same question without identities. For this analysis, a pass counted as waking when the resting spot was empty 5 s later. We calibrated this method using group 6-A with the identity labels ignored. Close passes were much rarer in group 5-B than in group 6-A (0.6 vs. 11.5 per animal and hour; Fig. 6D), and resting spots rarely emptied without a pass (2–11% within 5 s, vs. 18–45% in group 6-A). When passes did occur in 5-B, however, they also woke resting animals in this group (Fig. 6E). This was true at night as well as in the light (woken beyond baseline 0.31 at night, 40 passes; 0.17 in the light, 13 passes), compared with 0.24 and 0.19 in group 6-A.

In group 10-C (SLEAP positions, labels not proofread), close passes occurred 1.3 times per animal and hour (Fig. 6D), a value that is between groups 5-B and 6-A. Passes woke resting animals here too, but less often (0.10 beyond baseline in the light, Fig. 6E; 229 passes, 1.4 times the expected number, $P = 0.006$), mostly at the closest distances (0.58 beyond baseline for passes closer than 2 mm, 0.18 at 2–3.5 mm and 0.09 at 3.5–5 mm). In the dark, rest bouts were short and rarely approached (41 passes), and passes had no detectable effect (0.05 beyond baseline, $P = 0.36$; Fig. 6E).

Group 6-A was a heterogeneously sized group of animals, where 2 animals were much larger than the other 4 (size ratio 2.2, Table 1, Fig. S1G). We wondered whether larger animals were more effective at waking their neighbors compared to the smaller animals. We found that the size of the approaching animal made no consistent difference. Approaches by an animal more than 20% larger than the resting one (which made up about a quarter of all approaches) were somewhat more effective at awakening a neighbor at short range (for example, 0.57 vs. 0.50 in the dark and 0.50 vs. 0.33 in the light at 5 mm) but not when approaches up to 10 mm were counted (0.48 vs 0.51 in the dark and 0.40 vs. 0.39 in the light at 10 mm). However, the smallest animal was the most easily disturbed: 45 of 46 approaches in the dark made it move.

#### Spread and coupling of activity

The onset of swimming behavior also spread between animals in group 6-A. When one animal ended a rest bout, a resting neighbor started to swim within 3 s in 20% of cases, compared with 17% expected by chance (timelines shifted by 5–30 min (see Methods for more details); 23 of 60 animal pairs above chance; Fig. 6F). The effect was stronger between close neighbors (within 10 mm: 28% vs. 17% expected by chance) and this effect did not depend on which animal was larger. In group 3-A, starts of swimming spread as for group 6-A (15.8% vs. 11.1% after shifting; within 10 mm 18.2% vs. 10.4%; four of six directed pairs above their null).

Swimming activity was also coupled from moment to moment, but only between nearby animals (Fig. 6G). When one animal was moving, a neighbor less than 10 mm away was also moving in 68% (in the dark) and 61% (in the light) of samples, compared with 53% and 45% expected by chance (shifted timelines). For animals more than 30 mm apart, coupling hardly exceeded chance (55% vs. 53% and 47% vs. 45%). All six animals were quiet, or all six moving, at the same time about twice as often as expected by chance (all quiet: 4.1% vs. 1.4% of samples in the dark, 8.1% vs. 4.8% in the light; all moving: 4.8% vs. 2.5% and 2.7% vs. 1.3%).

We also wondered if within a group of animals, certain individuals were more likely to initiate or “lead” activity. We found that in the heterogeneously sized group of 6 animals (6-A), no single animal led the group. The other animals’ activity did not follow any one animal more than the reverse (lead index $-0.005$ to $+0.004$, all $P \geq 0.54$), and leadership was unrelated to body size (Spearman $\rho = 0.09$). Periods in which all six animals were quiet were too rare to tell who started group activity.

The homogeneously sized group of 3 animals (3-A, light session only) showed the same pattern. Activity was coupled only between nearby animals: when one animal was moving, another less than 10 mm away was moving in 53% of samples (24% expected by chance), but one more than 30 mm away in only 26% (24%). No animal led activity (lead index $-0.011$ to $+0.006$, all $P \geq 0.58$), and each animal ended periods of group quiet about as often as expected from its own activity (203 periods; all $P \geq 0.34$).

#### Ends of rest bouts and recovery of lost rest

In group 6-A, we had observed that the animals rested less in the dark compared to the light (Table 3). An animal can rest less because it either settles into rest less often, or because its rest ends sooner, which would be the case if it awoke on its own or if it was disturbed by a neighbor. In the dark, the animals of group 6-A settled about as often as in the light (mean of six animals: 181 vs. 199 bout starts per hour awake; lower in the dark in five of six animals, $P = 0.22$, sign test), but their rest bouts ended more often (269 vs. 203 ends per hour of rest; higher in the dark in all six animals, $P = 0.031$).

However, only a few of these ends were actually caused by neighbors: in the dark, only 8% of bouts ended following an approach (5% in the light). Without them, rest still ended more often in the dark (248 vs. 193 per hour of rest; all six animals, $P = 0.031$; Fig. 6H). Disturbance by neighbors therefore explained only a small part of the lower rest in the dark (estimated dark–light difference in rest $-8.7$ vs. $-8.1$ percentage points without approach-caused ends, see Methods for details). Rest also broke more readily in the dark than in the light when no other animal was within 10 mm (in four of six animals), and animals settled less often when a neighbor was within 10 mm than when none was within 20 mm (dark 151 vs. 197, light 181 vs. 201 starts per hour awake; five of six animals in each phase, $P = 0.22$, sign test).

In group 3-A (light session), approaches were rarer (4–10 per hour of rest) and accounted for less than 1% of bout ends, so that removing them changed the estimated rest (time in rest bouts of $\geq 3$ s, 66–73%) by less than 0.2 percentage points.

Neighbor interruptions also did not explain the drop of rest after lights-off and its recovery later in the night. If they had, resting animals should have been passed more often in the hours with little rest. The number of passes per hour did rise and fall with rest (group 6-A, first night: Spearman $\rho = 0.68$, $P = 0.021$; group 10-C: $\rho = 0.61$, $P = 0.047$), but only because more animals were resting and could be passed. The rate at which a resting animal was passed (passes per hour of rest) did not change with rest ($\rho = 0.09$, $P = 0.79$; $\rho = 0.34$, $P = 0.31$).

Although the amount of rest broken by neighbors was relatively small, we wondered if animals would still try to recover that lost rest, indicative of a “rest rebound”. They did not. Animals woken by a neighbor settled again just as quickly (median time 7–13 s) and rested just as long as animals whose rest ended on its own (sign tests, all $P \geq 0.22$). Over longer periods, animals that had been woken more often by neighbors in the preceding 30 min did not rest more in the following 10 min ($P = 0.91$, permutation test).

#### Wall following, circling and rest places

Group 6-A tadpoles spent about 90% of their time within 5 mm of the container wall (wall-following, also known as thigmotaxis), compared to 23% expected if they were spread evenly throughout the container (Table 3; Fig. 7A, B). Their body centers were typically 2–3 mm from the glass, and resting animals were at the wall 97% of the time in both the light and dark phases. Wall following continued in the dark: near-wall time was 89% vs. 95% (first session) and 90% vs. 90% (second session), with no consistent difference across animals (lower in the dark in 5 of 6; $P = 0.22$). The three large animals of group 3-A, tracked in the light only, stayed at the wall even more closely (98–99% of the time; resting animals 98–99%) and crossed the center only 4–5 times per hour (compared to 16–21 times per hour in the light for group 6-A).

Wall following was not specific to these two groups. In all eight groups, positions from the tracking-free analysis lay within 5 mm of the wall in 54–90% of observations in the light (per group, hours-weighted; 22–25% expected for an even spread; Fig. 7C; Table S7). These values are a lower bound: in group 6-A the same method gave 81% against about 90% with SLEAP identities, because animals at the glass were sometimes missed. Missed animals were more common in the dark, so light–dark differences in wall use were taken only from the SLEAP tracks.

In the first session, near-wall time dipped to about 80–85% in the first hours after lights-off and recovered by the late night; in the late night and morning of the second session, the animals spent 91–96% of their time near the wall and again crossed the center more often in the dark (12 vs. 7 per hour; 5 of 6 animals). Center crossings also varied between animals: one animal crossed the center fewer than 10 times per hour in both phases and both sessions (Fig. 7D).

Animals also reversed their circling direction more often in the dark (116 vs. 101 and 98 vs. 79 reversals per hour; 5 of 6 animals, $P = 0.22$; 6 of 6, $P = 0.031$, with the second session's excluded hour included; Fig. 7E).

After the lights turned on, we observed a burst of swimming behavior in the animals: they circled the wall more than twice as fast (150 vs. 65 laps per hour) and reversed more often (168 vs. 107 per hour; all six animals, $P = 0.031$). However, the animals showed no circling direction preference: each circled clockwise 45–56% of the time in the first session, in both phases.

Animals circling at the same time went the same way barely more often than with shifted timelines (dark: 33% vs. 32% of the time in the first session, 39% vs. 53% in the second). In the second session, all six animals circled counterclockwise more often in the dark (34% clockwise vs. 51% in the light), which was not seen in the first session; by the end of the same night, all six circled slightly clockwise more often in the dark (54% vs. 48% after lights-on).

In group 6-A, no animal had a strong preferred rest place ($R = 0.08–0.26$ per animal and light or dark phase, first session; Fig. S6A). Rest places shifted between periods, but about as much within a light or dark phase as across a light switch (mean shift 72° within a phase vs. 99° across a switch; significant shifts in 6 of 12 comparisons each). If the light determined where animals rested, their preferred rest place should move more across a light switch than between two periods of the same phase. It did so in only 3 of 6 animals ($P = 0.63$).

Brightness along the wall was uneven in both phases (visible light brightest on the left of the image, infrared at the upper right, Fig. S6B), but neither resting nor swimming followed it consistently. The mean correlations over all tracked parts of both sessions were $r = −0.20$ for rest in the light against visible light ($P = 0.37$) and $r = +0.07$ for rest in the dark against infrared ($P = 0.75$; rotation tests). Tracking quality did not shape these maps, since the tracks were not lost more often in bright sectors (first session: $r = +0.37$, $P = 0.47$, in light frames; $r = −0.13$, $P = 0.66$, in dark frames).

Late in the first night of group 6-A, the animals also favored the same part of the wall for rest (in five of six animals, 32–55% of wall rest fell in one sixth of the wall, against 4–25% in the evening), but they rested there at different times: two or more animals were there at once in only 6% of samples, scarcely more often than with shifted timelines, and then usually about 15 mm apart.

In the dark, the animals of group 10-C also left the wall more often: they spent 90% of the time within 5 mm of the wall, against 97% in the light, and crossed the center 104 times per hour, against 28 (both in 13 of 13 animal tracks). They also rested mostly at the part of the wall where the infrared illumination was brightest ($r = 0.74$, $P = 0.020$, rotation test). In the first session of group 6-A, this correlation pointed the same way but was not significant on its own ($r = 0.60$, $P = 0.085$); both groups combined, $P = 0.004$. Tracks were, however, lost somewhat less often where the infrared was brightest ($r = −0.64$, $P = 0.11$), which may contribute to this apparent preference.

In group 3-A, proofread SLEAP identities were available for one light period only (2 August; 6.3–6.7 h per animal; the session ended before lights-off), so light and dark could not be compared for individual animals. Each animal's rest was also spread along the wall ($R = 0.11–0.24$), but the three animals' preferred places lay on the same stretch of wall (129–174°; agreement across animals $R = 0.95$).

#### Avoidance of the earphone

We observed that the animals avoided the area around the earphone. In the SLEAP tracks (identities not proofread), the animals spent 1.5% of their time within 10 mm of the object's position in the 45 min before it was placed, but only 0.4% from 30 to 73 min after placement, although this zone covered 17% of the container. The share of rest spent in this zone fell from 1.4% to 0.4%.

The animals still avoided the object the next day. Pooled over animals, the zone around it held 1.5% of their time before placement, 0.66% over the rest of the afternoon and 0.37% the next morning, 17–21 h after placement.

The avoidance of the earphone was not a drift. Use of this zone had been rising before the object appeared (0.7% and 2.4% in the first and second half of the preceding 45 min), so the drop was not part of a trend.

The avoidance of the object was not due to animals hiding at the object and missing detection. Detection declined only gradually from the start of the recording (from 9.3 to 8.7 of 10 animals per frame) – there was no large reduction after the placement of the earphone. In the 73 min after placement, two or more animals went undetected for 30 s or longer only four times, for at most 41 s.

Importantly, other behavior did not change after the introduction of the earphone. Rest (58% vs. 57%), speed (5.5 vs. 5.6 mm/s), time near the wall (93% in both periods) and center crossings (39 vs. 32 per hour) were similar before and after placement.

The wall next to the object had already been used less than expected before it was placed (4.0% of wall time; 11% expected) and did not change; the avoidance concerned the water around the object rather than the wall beside it. In group 3-A, where the earphone stood in the container from the start, the stretch of wall next to it took only about 1% of the animals' wall time (11% expected), consistent with avoidance, although without a recording before placement a preexisting preference for other parts of the wall cannot be excluded.

In group 3-A, where the earphone hung at the wall and reached 8–37 mm into the container (Fig. S1H), the animals were near it (3–12 mm from its edge) much less often than expected from their own distances to the wall in the light (2.4% of animals vs. 15.5% expected; ratio 0.15), but only moderately so in the dark (8.3% vs. 13.6%; ratio 0.61; Table S8). The ratio was lower in the light than in the dark in all three sessions with a usable dark phase (2–3, 5–6 and 6–7 August; the sessions share the same animals).

The dark phases of 3–4 and 4–5 August were excluded because detection fell below 40% of the animals (Methods), and the first session (2 August) contained only the first 21 min after lights-off. In these nights, animals were seen resting at and under the earphone, where neither method could reliably tell them from the earphone itself (Fig. S5).

The difference remained when the zone was moved farther from the earphone (6–15 mm instead of 3–12 mm; light 0.30, dark 0.70; lower in the light in all three sessions), so it was not caused by animals hidden next to the earphone. SLEAP positions, which also capture animals touching the earphone, confirmed the avoidance in the light session tracked with SLEAP (2 August, 8.0 h): within 12 mm, the animals spent 2.3% of their time against 13.5% expected (ratio 0.17; 0.18 for 3–12 mm, as in the tracking-free analysis, which gave 0.11), below 0.33 in every hour, and animals almost never touched it. In the same session all three animals rested at the same part of the wall (agreement of preferred rest angles $R = 0.95$, at 129–174°), on the side of the container opposite the earphone (350–354°). The earphone's position did not predict how much time the animals spent away from the wall, which varied between days (7–42% in the light), and removing it on 7 August did not change this time (43% in the 37 min before, 39% in the hour after).

Group 10-C showed the same light dependence (Table S9). Here the earphone hung in open water, 12–18 mm from the wall, so few animals would have been near it by chance (3–12%). On the first day and night after placement the animals were near it an eighth as often as expected in the light (ratio 0.12) and about 40% as often in the dark (0.41); over all sessions with the earphone the ratios were 0.40 (light, 19.0 h) and 0.75 (dark, 23.3 h).

Avoidance in the light weakened over the following days (0.53 and 0.34), and in the second night it was absent (0.95). The place itself was not avoided before the earphone was there: the phantom outline gave ratios of 0.86 in the light (25.0 h; 0.73–1.09 per session) and 0.85 in the dark (23.7 h). The SLEAP positions of 31 July–1 August confirmed the light–dark difference: animals were 3–12 mm from the earphone 0.39 times as often as expected in the light (8.7 h) and 0.62 times in the dark (11.1 h; including contact, 0–12 mm, 0.39 and 0.70; 0.40–0.99 in the 12 dark periods of about 1 h). Avoidance in the light was weaker with SLEAP than in the tracking-free analysis (0.12 on the first day), perhaps because SLEAP also finds animals that the tracking-free analysis misses next to the dark object.

#### Playbacks

In the SLEAP tracks of group 10-C, which cover all 21 playbacks of the session, nine in the light and twelve in the dark, resting animals did not leave their spot more often after a sound than at control times: in the dark, 1 of 11 animals that had rested for at least 10 s left its spot within 3 s of a sound, against 5 of 68 at control times (difference +2 percentage points; 95% CI −10 to +31), and in the light 0 of 12 against 2 of 54 (all playbacks: −1 percentage point; 95% CI −8 to +16).

The tracking-free analysis of the same session and playbacks (about three control times per playback) agreed: still animals started swimming within 3 s after 8% of sounds in the dark (1 of 13 animal-events) against 11% of control times (9 of 80; $P = 1$), and after 20% of sounds in the light (2 of 10) against 10% at control times (5 of 51; $P = 0.32$) and 10% at the same events 10 s before the sound ($P = 1$). The fraction of animals swimming did not rise after sounds (dark +3 vs. −2 percentage points at control times, $P = 0.46$; light +5 vs. −1, $P = 0.7$), and active animals did not freeze more often after sounds (all $P \geq 0.07$).

### Supplementary Tables S3–S9

| Class | Rule (3-s window) | Threshold |
| --- | --- | --- |
| *Swimming* | > SwimPx displacement in the first 1 s and ≥ SwimPx/2 net in 3 s, or a path > 3 × SwimPx that also gets somewhere | 8 px (≈1.6 mm) |
| *In place* | path > InPlacePx, net displacement < half of the path | 7 px (≈1.4 mm) |
| *Still* | none of the above, net displacement < StillPx | 4 px (≈0.8 mm) |
| *Drifting* | the rest: slow, steady displacement | – |

**Table S3. Movement classes.** The same thresholds were used for all groups, in light and dark; mm values at about 5 px per mm (4.96–5.13 px per mm; see Supplementary Methods, “Scale and image calibration”).

| | Dark (160 samples) | Light (191 samples) |
| --- | --- | --- |
| SLEAP animals per frame (of 6) | 5.4 | 5.7 |
| Detected by our method | 75% | 71% |
| Detected, SLEAP class still / swimming | 78% / 70% | 71% / 64% |
| Detections without a SLEAP animal per frame | 1.8 | 1.9 |
| Still fraction: ours / all SLEAP animals followed / SLEAP positions alone | 9% / 8% / 5% | 14% / 9% / 7% |
| Class agreement (animals followed by both) | 83% | 84% |

**Table S4. Comparison with SLEAP.** Group 6-A, 24 July, 3 h around lights-off

| | Quiet | Fidget | Swim | N (animals × clips) |
| --- | --- | --- | --- | --- |
| Dark | 11% | 46% | 43% | 360 |
| Light | 6% | 52% | 43% | 432 |
| Light, degraded to dark quality | 7% | 44% | 49% | 360 |

**Table S5. Behavioral state before playbacks and control times (group 3-A, blind manual scoring).** State of each animal in the seconds before a sound playback or a randomly chosen control time (two thirds of the clips). N, number of animal scorings (each clip was scored for each of the three animals: 120 clips in the dark, 144 in the light, 120 degraded).

| Group (dates) | Positions | Rest, dark | Rest, light |
| --- | --- | --- | --- |
| Group 5-B (19–20 Jul) | DeepLabCut, unfiltered | 94% | 88% |
| Group 6-A, session 1<br>(23–24 Jul) | SLEAP | 43%<br>(per animal 45%) | 56% (per animal 60%) |
| Group 6-A, session 2<br>(24–25 Jul) | SLEAP | 41%<br>(per animal 44%) | 59% (per animal 64%) |
| Group 5-A<br>(10 Jul, day 1) | DeepLabCut, unfiltered | –<br>(1.9 of 5 animals found) | 62% |
| Group 5-C<br>(25 Jul, 12:08–16:08) | DeepLabCut, unfiltered | –<br>(light only) | 47% |
| Group 10-C<br>(31 Jul–1 Aug) | SLEAP, labels not proofread | 58%<br>(whole night) | 76% |
| Group 3-A<br>(2 Aug) | SLEAP, proofread identities | –<br>(light only) | 73% |

**Table S6. Identity-free rest by group.** An animal was counted as resting when a detection lay within 2.5 mm of its position both 1 s before and 1 s after. Values in parentheses: rest per animal (speed below 2.5 mm/s over ±1 s), for group 6-A, whose identities were proofread. Values are for the periods given in the first column, from the SLEAP or DeepLabCut detections. For group 10-C, the tracks used for Fig. 5 gave somewhat lower rest (dark 50%, light 71%) but a similar light–dark difference.

| Group | Phase | Sessions | Hours | Near wall (%) | Range across sessions (%) | Expected (%) |
| --- | --- | --- | --- | --- | --- | --- |
| 10-A | light | 3 | 36.6 | 79 | 76–95 | 23 |
| | dark | 2 | 38.1 | 77 | 70–93 | 23 |
| 10-B | light | 3 | 34.7 | 82 | 81–94 | 24 |
| | dark | 1 | 35.6 | 57 | – | 24 |
| 10-C | light | 6 | 44.4 | 90 | 81–95 | 24 |
| | dark | 5 | 47.1 | 89 | 75–92 | 24 |
| 6-A | light | 7 | 29.2 | 81 | 68–92 | 24 |
| | dark | 3 | 23.7 | 69 | 63–94 | 24 |
| 5-A | light | 8 | 50.4 | 71 | 64–82 | 23 |
| | dark | 4 | 45.2 | 72 | 68–76 | 23 |
| 5-B | light | 2 | 45.9 | 79 | 78–85 | 25 |
| | dark | 2 | 47.5 | 57 | 53–67 | 25 |
| 5-C | light | 5 | 27.7 | 54 | 51–58 | 22 |
| | dark | 4 | 43.1 | 74 | 71–76 | 22 |
| 3-A | light | 6 | 58.6 | 80 | 60–96 | 25 |
| | dark | 3 | 35.2 | 78 | 71–88 | 25 |

**Table S7. Time near the wall in all groups, light and dark phase (tracking-free positions;** within 5 mm of the wall, whose radius was the median of the group's session fits). Near wall, hours-weighted mean over sessions; expected, share for an even spread over the container. Animals at the glass were missed more often in the dark, so dark values are lower bounds and were not used to compare light and dark (Results). Group 3-A: dark phases of 3–4 and 4–5 August excluded (detection below 40%).

| Session | Light, h | Dark, h | Light, 3–12 mm | Dark, 3–12 mm | Light, 6–15 mm | Dark, 6–15 mm |
| --- | --- | --- | --- | --- | --- | --- |
| 2 Aug, day | 8.9 | 0.3** | 0.11 | 0.00** | 0.24 | 0.10** |
| 2–3 Aug | 2.5 | 11.4 | 0.40 | 0.69 | 0.50 | 0.73 |
| 3–4 Aug | 13.0 | 10.6 | 0.15 | –* | 0.36 | –* |
| 4–5 Aug | 17.1 | 11.9 | 0.18 | –* | 0.29 | –* |
| 5–6 Aug | 15.1 | 12.3 | 0.10 | 0.46 | 0.22 | 0.58 |
| 6–7 Aug | 1.3 | 11.4 | 0.18 | 0.73 | 0.68 | 0.81 |
| All | 57.8 | 35.5 | 0.15 | 0.61 | 0.30 | 0.70 |

**Table S8. Animals near the earphone relative to expectation, group 3-A (observed / expected share near the earphone; expected = the same positions at random angles).** A ratio of 1 means no avoidance; below 1, avoidance. *Excluded: in these dark phases tracking-free detection found fewer than 40% of the hand-marked animals, and SLEAP could not replace them because animals at or under the earphone were often missed (Methods). **Only the 21 min after lights-off; the earphone handling 14:50–15:50, when the image darkened for 23 min, was excluded.

| Period | Earphone | Light, h | Light | Dark, h | Dark |
| --- | --- | --- | --- | --- | --- |
| 29 Jul – 31 Jul 15:14 | none (phantom) | 25.0 | 0.86 | 23.7 | 0.85 |
| 31 Jul 16:12 – 1 Aug 12:46 | placed | 8.7 | 0.12 | 11.8 | 0.41 |
| 1 Aug 12:48 – 21:16 | in place | 7.8 | 0.53* | 0.6 | 0.47 |
| 1 Aug 21:42 – 2 Aug 10:59 | in place | 2.5 | 0.34 | 10.8 | 0.95 |
| All with earphone | | 19.0 | 0.40 | 23.3 | 0.75 |

**Table S9. Animals near the earphone relative to expectation, group 10-C (3–12 mm; observed / expected).** *Overexposed light phase after a change of camera position. Dark detection in this group: 3–7 of 10 animals per sample.
